# LENS: edge-set enrichment and leading-edge localization for connectome-wide association studies

**DOI:** 10.64898/2026.12.16.774729

**Authors:** Zhipeng Cao

**Affiliations:** Shanghai Xuhui Mental Health Center, Shanghai, China; School of Mental Health, Wenzhou Medical University, Zhejiang Province, China

**Keywords:** connectomics, edge-set enrichment, leading-edge localization, functional connectivity, brain development, permutation testing

## Abstract

Connectome-wide studies yield thousands of brain–phenotype associations whose organization across brain systems can be difficult to interpret. Here we introduce Leading Edge Networks (LENS), a permutation-based framework that tests whether predefined sets of connections are enriched at either end of a connectome-wide association ranking and identifies the connections contributing most to enrichment. Simulations demonstrated near-nominal false-positive rates under the complete null, sensitivity to distributed effects within edge sets, and recovery of affected connections following target detection. We then applied LENS to functional connectivity data from five developmental cohorts. Positive age associations were enriched within and between attention networks in three cohorts, with greater overlap of the contributing connections than expected by chance. To examine whether LENS generalizes beyond canonical networks, we defined edge sets using molecular maps and anatomical connectivity. These analyses revealed negative age associations with morphometric similarity among dopamine D1 receptor-rich regions in humans and enrichment of reciprocal structural connections among highly ranked functional connections in zebrafish larvae. By combining set-level inference with connection-level localization, LENS provides a common framework for examining how brain–phenotype associations are organized across biologically defined systems.

## Introduction

Many neuroimaging studies aim to examine how individual differences in brain organization relate to behavior and disease. Connectome analyses provide a natural framework for studying such relationships by representing interregional functional or structural connectivity as participant-level edges. These approaches have shown that distributed connectivity patterns can distinguish individuals, predict variation in cognition and behavior, and relate to broad dimensions of psychopathology (Finn et al., 2015; Smith et al., 2015; Shen et al., 2017; Xia et al., 2018). In a typical connectome-wide association study (CWAS), each edge is tested for association with a phenotype, yielding a high-dimensional map of edgewise association statistics.

The scientific question, however, often extends beyond identifying individual associated edges to examining how these associations are organized across larger-scale brain systems or other biologically meaningful classes of connections. Structural and functional connectomes exhibit pronounced mesoscale organization, in which brain regions form communities with relatively strong within-system connectivity and selective interactions with other systems (Hagmann et al., 2008; Meunier et al., 2010; Power et al., 2011; Sporns & Betzel, 2016). Widely used functional network partitions provide established descriptions of this mesoscale architecture across parcellation schemes and spatial resolutions (Power et al., 2011; Yeo et al., 2011; Gordon et al., 2016; Schaefer et al., 2018; Ji et al., 2019). These partitions provide a natural basis for testing whether edgewise associations are preferentially concentrated within or between specific brain networks. However, these canonical networks represent only one way to define biologically meaningful edge sets. Increasingly available multimodal brain annotations provide additional bases for defining edge sets according to molecular, transcriptomic, microstructural, developmental, or other biological properties (Markello et al., 2022; Hansen et al., 2022). These annotations broaden the biological questions that can be asked of connectome-wide association maps.

Several strategies have been developed to move inference beyond individual edges. The network-based statistic (NBS), for example, identifies connected components formed by suprathreshold edges and evaluates those components as the unit of inference (Zalesky et al., 2010). NBS is suited to detecting topologically contiguous effects, with the resulting subnetworks defined by the observed associations. It does not directly test whether phenotype-related effects are preferentially organized within a predefined brain system or another biologically motivated class of connections. When the target is a predefined set of connections, such as the edges within or between canonical brain networks, a central methodological choice is how to summarize the evidence carried by their constituent edges. One strategy is to threshold edgewise associations and test whether the selected connections are over-represented within particular edge sets using hypergeometric procedures (Khatri et al., 2012; Eggebrecht et al., 2017; Li et al., 2024). Alternative approaches avoid selecting individual edges and evaluate a summary of the complete edgewise association profile against empirical null distribution. The constrained network-based statistic (cNBS), for example, represents a predefined subnetwork by the mean of its edgewise statistics (Noble & Scheinost, 2020), while the Network-level Analysis toolbox supports several alternative statistics, including t-based, Wilcoxon, and Kolmogorov–Smirnov tests, alongside threshold-based χ² and hypergeometric procedures (WheelockLab, n.d.). Together, these approaches provide complementary ways to test predefined edge sets, with different statistics capturing different aspects of the underlying edgewise association profile.

A separate rank-based formulation is provided by the weighted running-sum statistic used in Gene Set Enrichment Analysis (GSEA). GSEA tests whether members of a predefined set are disproportionately concentrated toward either end of the complete association ranking (Subramanian et al., 2005). The same running-sum statistic also defines a leading-edge subset, identifying the set members that contribute most to the observed enrichment. This approach has recently been adapted to regional and vertexwise brain–phenotype association maps through Network Enrichment Significance Testing (NEST; Weinstein et al., 2024). NEST was not designed for connectome-wide edgewise association maps and did not extend the leading-edge concept to localize connections within an enriched edge set. A framework that combines ranked enrichment of predefined connectome edge sets with localization of the connections driving that enrichment remains lacking.

Here, we introduce Leading Edge Networks (LENS), a ranked-enrichment framework for edge-set inference in connectome-wide association studies. LENS tests whether members of a predefined edge set are concentrated toward either end of the complete connectome-wide association ranking and identifies the leading-edge subnetwork contributing to that enrichment. We evaluated false-positive control, detection power, and leading-edge recovery using fully generative simulations and PNC-informed semi-simulations that preserve empirical edge dependence. We then applied LENS to age-related functional and morphological connectomes across five developmental cohorts, tested PET-defined molecular edge sets, and extended the framework to calcium-derived functional connectivity in larval zebrafish. LENS is implemented in the open-source Python package conlens (https://zh1peng.github.io/conlens/).

## Methods

### LENS framework

Leading Edge Networks (LENS) is an enrichment framework for testing whether a predefined set of connectome edges is concentrated toward either end of the connectome-wide association ranking (Figure 1). The framework extends the logic of preranked GSEA to edgewise associations (Subramanian et al., 2005), and provides set-level inference for each predefined edge set. For significantly enriched sets, LENS further identifies the leading-edge connections associated with the selected maximum or minimum of the running-sum curve. Full mathematical definitions are provided in Supplementary Methods, Mathematical definition of LENS.

**Figure 1.**
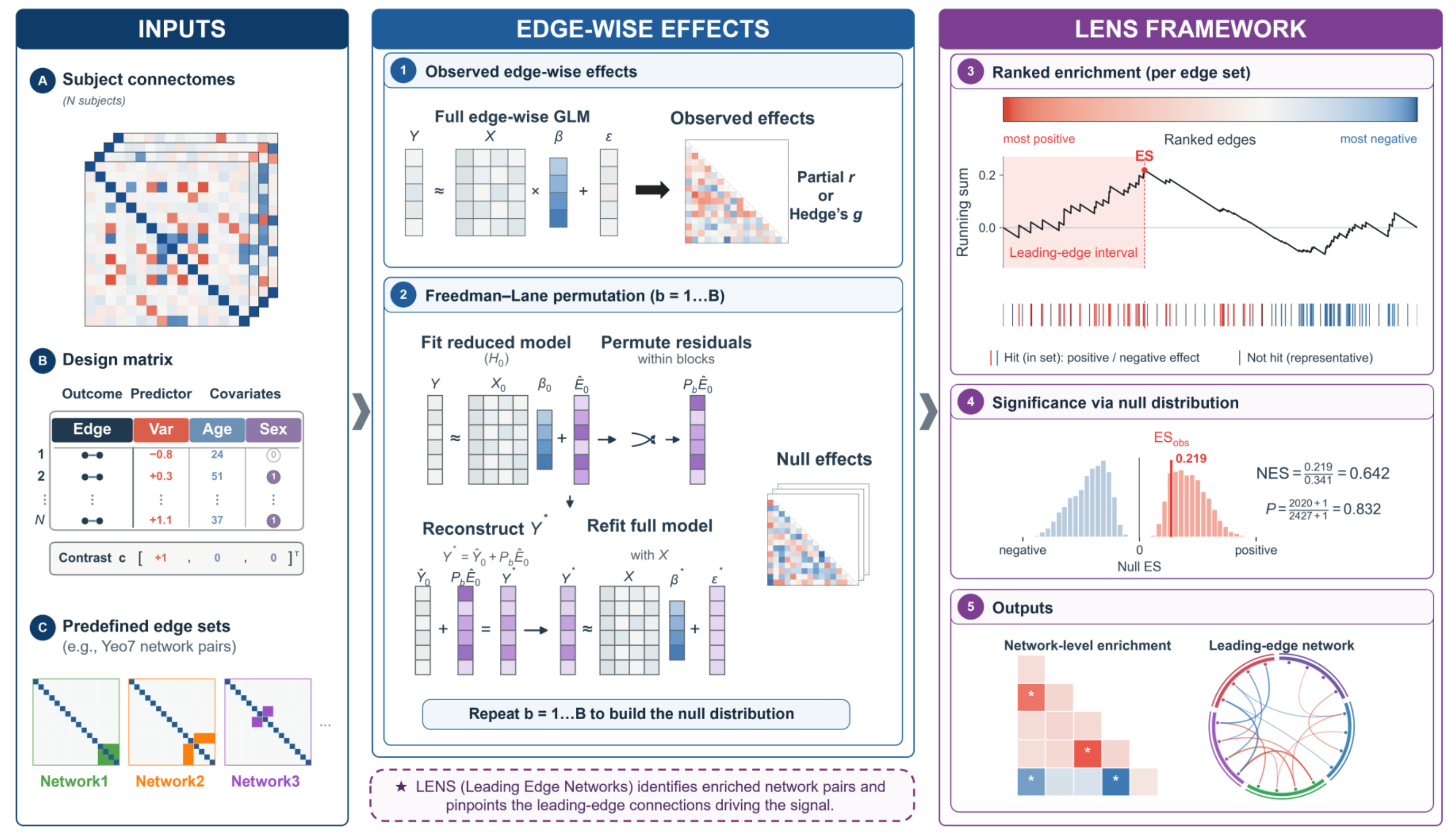
Overview of the Leading Edge Networks (LENS) workflow. Left: Inputs include participant-level connectomes, a statistical design specifying the effect of interest and nuisance covariates, and predefined edge sets. **Middle**: A general linear model (GLM) is fitted to each edge to obtain a signed connectome-wide association statistic. Under the Freedman–Lane procedure, reduced-model residuals are permuted across participants, with the same permutation applied jointly to all edges within valid exchangeability blocks. The full edgewise model is then refitted to generate a permuted association profile. **Right**: All valid edges are ranked from the most positive to the most negative association. For each predefined edge set, LENS evaluates the complete ranked list using a weighted running sum that increases at set members and decreases at nonmembers. The larger absolute deviation of the running sum from zero defines the enrichment score (ES), with its sign indicating enrichment direction. The observed ES is compared with same-direction permutation scores to obtain the normalized enrichment score (NES) and empirical *P* value, followed by multiple-comparison correction across sets. For sets that survive correction, leading-edge analysis identifies the subset of connections contributing to the selected maximum or minimum of the running-sum curve and reconstructs them as a leading-edge network.

#### Connectome-wide association statistics

Let **Y** ∈ ℝ*^n^*^×*m*^ denote the participant-by-edge matrix, where *n* is the number of participants and *m* is the number of valid edges. For each edge *e*, we fit the general linear model

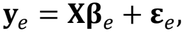

where **X** contains the predictor of interest and any prespecified nuisance covariates. A contrast vector **c** defines the effect to be tested, with corresponding edgewise statistic

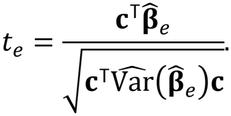

LENS uses a signed statistic *s_e_* to order all edges from the strongest positive to the strongest negative association. The statistic must retain effect direction and be comparable across tested edges. Suitable choices include *t* or *z* statistics, partial correlations, and standardized group effects. In *conlens*, continuous predictors are reported by default as covariate-adjusted partial *r*, whereas binary group contrasts are reported as covariate-adjusted Hedges’ *g*. The same statistic definition is used for the observed and permuted data. Definitions of partial r and covariate-adjusted Hedges’ g are provided in Supplementary Methods.

#### Definition of predefined edge sets

Let ℰ denote the set of edges and let S_1_, … , S*_K_* denote the predefined edge sets to be tested, with S*_k_* ⊂ ℰ . Edge sets were defined independently of the association scores, using network membership, molecular annotations or structural connectivity.

When nodes are assigned to one of *M* mutually exclusive categories, LENS can define one edge set for each unordered within- or between-category pair, yielding *M*(*M* + 1)/2sets. For example, the Yeo 7-network partition generates 7 within-network and 21 between-network sets (Yeo et al., 2011). For a single continuous annotation map, an edge set can be defined by selecting nodes according to the annotation, for example parcels with high receptor density, and including the edges among those selected nodes. Edge sets derived from different annotation maps may overlap because their selected node sets are not necessarily mutually exclusive.

#### Ranked enrichment statistic

All valid edges are ordered by *s_e_*, from the most positive to the most negative association. For each target set, LENS moves through the ranked list and calculates a weighted running sum. The running sum increases when the current edge belongs to the target set, with the increment weighted by the magnitude of the statistic, and decreases by a constant amount when the edge is not a set member.

The enrichment score (ES) is defined as the larger absolute deviation of the running sum from zero, with the sign determined by whether this deviation occurs at the positive maximum or negative minimum of the running-sum curve. A positive ES indicates that set members accumulate toward the positive end of the list, whereas a negative ES indicates accumulation toward the negative end. This rank-based formulation uses the full edgewise association profile without requiring an edgewise significance threshold. Because enrichment is evaluated across the complete edge ranking, the ES reflects the position of set members relative to all other edges. Complete definitions of the running sum and the deterministic selection of the positive maximum or negative minimum are provided in Supplementary Methods.

#### Permutation and multiple-comparison correction

Statistical significance was assessed using participant-level permutation testing to account for dependence among edges estimated from the same connectomes. When nuisance covariates were included, LENS used the Freedman–Lane procedure (Freedman & Lane, 1983; Winkler et al., 2014). The reduced model was first fitted without the effect of interest, and its residuals were permuted across participants. The same participant permutation was applied jointly to all edges, after which the permuted outcome matrix was reconstructed and the full edgewise model was refitted. This procedure generated a complete permuted association map while preserving the cross-edge dependence. When observations were not freely exchangeable, permutations were restricted within predefined exchangeability blocks, such as study site or family. We calibrated each set’s enrichment score against the joint null of zero adjusted association at every edge. Because the ranking spans the whole connectome, effects outside a set can change its score. The leading edge identifies contributors to the observed score and carries no edgewise significance guarantee.

For each permutation, the complete edge ranking is recomputed, and an ES is calculated for every tested set. The observed ES is then normalized against the null ES distribution in the same direction to obtain the normalized enrichment score (NES). The empirical *P* value is calculated as the proportion of same-direction null ES values that are equal to or greater than the observed ES for positive enrichment, or equal to or smaller than the observed ES for negative enrichment. A plus-one correction was applied to avoid zero empirical *P* values (Phipson & Smyth, 2010). Within each analysis, one observed-direction *P* value is obtained for each edge set and adjusted across the full family of tested sets using the Benjamini–Hochberg procedure (Benjamini & Hochberg, 1995). Unless stated otherwise, set-level enrichment is considered statistically supported at *q* ≤ 0.05.

#### Leading-edge localization

Leading edges were computed for all scored sets, and interpretation focused on those meeting the correction threshold for each analysis. For positive enrichment, the leading edge comprises set members from the positive end of the ranking through the first occurrence of the running-sum maximum. For negative enrichment, it comprises set members ranked after the last occurrence of the running-sum minimum. Using the first maximum and last minimum provides deterministic boundaries when the running-sum curve contains a plateau. The selected connections are reconstructed as a leading-edge graph containing the contributing edges and their incident nodes. This graph provides within-set localization of the enrichment and can be visualized or summarized at the edge and node levels.

### Empirical connectome datasets

Empirical connectomes were obtained from Reproducible Brain Charts (RBC; Shafiei et al., 2025), which provides uniformly organized imaging derivatives from five developmental cohorts: the Healthy Brain Network (HBN; Alexander et al., 2017), Philadelphia Neurodevelopmental Cohort (PNC; Satterthwaite et al., 2014), Nathan Kline Institute–Rockland Sample (NKI-RS; Nooner et al., 2012), Brazilian High Risk Cohort Study for Childhood Psychiatric Disorders (BHRC; Salum et al., 2015), and developmental Chinese Color Nest Project (devCCNP; Liu et al., 2021; Fan et al., 2023). PNC was selected for the semi-simulation because it provided a relatively large community-based developmental sample with both MSN and FC data. The empirical age analyses were performed separately in all five cohorts. We focus on FC for canonical network pairs and MSN for PET-defined sets. The five original studies obtained ethics approval and written consent from participants or their parents or legal guardians (Shafiei et al., 2025).

#### Participants and quality control

Participants were eligible if they were 5–24 years old and had complete age, sex, site, and modality-specific quality-control variables. At the primary 200-node resolution, the MSN samples comprised HBN (*n* = 1,392; age range, 5.02–21.90 years), PNC (*n* = 1,438; 8.17–23.08 years), NKI-RS (*n* = 338; 6.17–23.92 years), BHRC (*n* = 542; 5.83–14.34 years), and devCCNP (*n* = 178; 6.53–17.91 years). The corresponding FC samples were HBN (*n* = 1,421), PNC (*n* = 1,224), NKI-RS (*n* = 405), BHRC (*n* = 546), and devCCNP (*n* = 190), with the same cohort-specific age ranges (Table S13). T1-weighted data were included if they passed the RBC study-level visual quality assessment and had complete regional morphometric measurements. Eligible resting-state runs had an initial median framewise displacement (FD) of 0.2 mm or less, at least 240 s of retained data, an available mean FD, and a valid FC matrix. The released XCP-D workflows removed dummy volumes and used no additional framewise FD censoring threshold.

#### Cortical parcellation and network edge sets

The RBC resource provided harmonized structural and functional imaging derivatives. Both MSN and FC connectomes were constructed using Schaefer cortical parcellations (Schaefer et al., 2018) and their corresponding Yeo seven-network assignments (Yeo et al., 2011). The primary analysis used the Schaefer200 cortical parcellation, corresponding to 19,900 unique undirected edges. Sensitivity analyses were performed at 100 nodes (4,950 edges) and 300 nodes (44,850 edges). Each edge was assigned to one of 28 unordered within- or between-network sets defined by the visual (VIS), somatomotor (SMN), dorsal attention (DAN), ventral attention/salience (VAN), limbic (LIM), frontoparietal control (FPN), and default-mode (DMN) systems.

#### Morphological similarity networks

MSNs were constructed from regional cortical morphometric measures derived from FreeSurfer output (Fischl, 2012; Shafiei et al., 2025). For each participant and cortical parcel, we used cortical thickness, surface area, gray-matter volume, mean curvature, and Gaussian curvature. Each feature was standardized across cortical parcels within participant, and morphological similarity between each pair of parcels was calculated as the Pearson correlation between their five-feature morphometric profiles (Seidlitz et al., 2018). Estimated total intracranial volume and total Euler number were included as nuisance covariates.

#### Functional connectomes

Cortical Pearson correlation matrices were obtained from the RBC fMRIPrep/XCP-D release (Esteban et al., 2019; Mehta et al., 2024; Shafiei et al., 2025). The five workflows ran XCP-D 0.10.6 in LINC mode with 36 nuisance regressors, including the global signal, and a 0.01–0.08 Hz band-pass filter. Correlations were computed from unsmoothed parcel time series. We retained the Schaefer cortical parcels and Fisher-transformed the correlations before participant-level aggregation. For BHRC, which included multiple sessions per participant, only the earliest eligible session was included in the analysis. For NKI-RS and devCCNP, only baseline data were included (BAS1 and first-wave session 1, respectively). When multiple eligible runs were available within a session, edgewise Fisher-z values were averaged across runs using weights based on the amount of retained data. Mean framewise displacement was combined using the same weighting scheme, and retained duration was summed across runs.

### Generative simulations

#### Connectome model and analysis

The generative simulations provided complete control over the true edge effects, allowing false-positive rates, detection power, network prioritization, and leading-edge recovery to be evaluated against known ground truth. Each simulated participant had a 30-node undirected connectome partitioned into five modules of six nodes. The resulting 435 edges formed 15 predefined module-pair sets. Within-module sets contained 15 edges and between-module sets contained 36 edges.

For an edge joining nodes *u* and *v* in module pair ℎ, the simulated value for participant *i* was

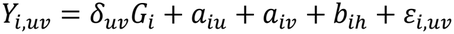

where *G_i_* indicated group membership, *δ_uv_* specified the standardized group effect for edge *e*, *a_iu_* and *a_iv_* represented participant-specific effects associated with the two incident nodes, *b_i_*_ℎ_ represented a participant-specific module-pair effect, and *ε_i_*_,*uv*_ was an edge-specific residual. All random terms were independent Gaussian draws. Cross-edge dependence was introduced through the shared node and module-pair terms. The node, module-pair, and residual variances were 0.02, 0.03, and 0.93 under low dependence, 0.08, 0.14, and 0.70 under medium dependence, and 0.16, 0.28, and 0.40 under high dependence. Each simulation condition included two equally sized groups, with 50, 100, or 200 participants in each group.

In each simulation iteration, all 435 edges were ranked by Hedges’ *g* for the group contrast. LENS was applied to all 15 sets using the default weighting exponent of one, such that the contribution of each set member to the running sum was proportional to the absolute magnitude of the statistic. Empirical *P* values were calculated from 999 participant-level Freedman–Lane permutations. Because the simulated models included no nuisance covariates, the reduced model contained only an intercept.

#### Target rejection under the complete null and a shared-node alternative

We evaluated the false-positive rate under the complete null and rejection of the unaffected target under a shared-node alternative. The M0–M1 target set contained 36 edges. Under the complete null, all edge effects were zero. Under the shared-node alternative, the M0–M1 target remained unaffected, while 22 of the 36 edges in the M0–M2 set received a positive standardized effect of 0.30. Each scenario combined three sample sizes with three dependence levels, yielding nine conditions with 5,000 iterations each. The rejection rate was the proportion of iterations in which M0–M1 was rejected at unadjusted *P* ≤ 0.05.

#### Detection power and network prioritization

Power was first evaluated in a single-target design under medium dependence. The M0–M1 target set contained 4, 12, or 24 affected edges, each with a positive standardized effect of 0.20 or 0.35, while no effect was assigned to the remaining edges. These conditions were evaluated with 50, 100, or 200 participants per group, using 1,000 simulation iterations per condition. The target set contained 36 edges, and signal density was varied by changing the number of affected edges. Power was defined as the proportion of replicates in which the prespecified target set was detected at an unadjusted P ≤ 0.05. As a sensitivity analysis, we also calculated the proportion in which the target remained significant after Benjamini–Hochberg correction across all 15 sets (adjusted P ≤ 0.05).

A second design tested whether LENS could prioritize one network among several networks containing signal. The 10 between-module sets were treated as candidate networks, and one was randomly designated as the target in each iteration. Each of the remaining nine candidates contained two randomly selected affected edges, whereas the target contained 2, 4, 12, or 24 affected edges. All affected edges had a positive standardized effect of 0.20, and all remaining edges were null. The design included 1,000 iterations for each combination of target signal density and sample size. Candidate networks were ranked by empirical P value. We summarized prioritization by the probability of ranking first (with credit shared equally among tied networks), mean target rank, mean reciprocal rank, and the probability of ranking in the top three. Target detection rates were also calculated at an unadjusted P ≤ 0.05 and after Benjamini–Hochberg correction across the 10 candidates (adjusted P ≤ 0.05).

#### Leading-edge recovery and directional sensitivity

Leading-edge recovery was evaluated to determine how accurately the localized leading-edge connections recovered the edges with known simulated effects. The analysis was restricted to iterations in which the target set was detected, defined as raw *P* ≤ 0.05 in the single-target design and BH-adjusted *q* ≤ 0.05 across the 10 candidate sets in the multi-network design. Precision was the proportion of leading-edge connections that were truly affected, whereas recall was the proportion of affected target connections recovered in the leading edge. The F1 score was calculated as the harmonic mean of precision and recall. To assess whether localization exceeded that expected from selecting the same number of edges at random, the observed F1 score was compared with the expected F1 score of a random subset of equal size drawn from the target set. We used 20,000 bootstrap resamples to estimate 95% confidence intervals for the mean F1 gain over random subsets, weighting simulation conditions equally.

Mixed-direction effects were simulated under the medium-dependence setting with 50 or 100 participants per group (Table S4). In each replicate, one of the ten between-module sets was randomly selected as the target. We sampled 24 of its 36 edges and two edges from each of the other nine sets without replacement. Each affected edge received a standardized group difference of +0.20 or −0.20. Signs were randomly assigned to give 12 positive and 12 negative target edges, 16 positive and 8 negative, or 8 positive and 16 negative. Among the 18 pooled background edges, the corresponding positive and negative counts were 9 and 9, 12 and 6, or 6 and 12. Each condition comprised 1,000 replicates with 999 Freedman–Lane permutations per replicate. In every replicate, the direction assigned to the target was the sign of the largest absolute excursion of its enrichment running sum. Leading-edge recovery was evaluated only when the target was detected at BH-adjusted q ≤ 0.05 across the ten sets. Precision, recall, and F1 were calculated first against the affected target edges whose sign matched the selected direction, and then against all 24 affected target edges.

### PNC-informed semi-simulations

#### Purpose and empirical null maps

Fully generative simulations provide known ground truth but cannot fully reproduce the dependence structure of empirical connectomes. We therefore injected known signals into permutation-derived null association maps from PNC to evaluate LENS under more realistic empirical conditions. The semi-simulation included 1,144 PNC participants with valid MSN and FC data. Both modalities were represented using the same 200 cortical nodes, 19,900 edges, and 28 Yeo-7 network-pair sets, ranging in size from 66 to 1,610 edges (Tables S7 and S10). Age was the variable of interest. MSN models adjusted for sex, estimated total intracranial volume (eTIV), and total Euler number, whereas FC models adjusted for sex, weighted mean framewise displacement, and log-transformed retained scan duration. Age and continuous nuisance variables were standardized before model fitting. Freedman–Lane permutations were performed across participants, with the same participant-index permutation applied to the reduced-model residuals of both modalities in each iteration to preserve cross-modal correspondence. For each modality and network pair, we used 4,999 permutation maps to estimate the reference distribution and 1,000 separate maps to evaluate calibration and signal recovery. All injection conditions used the same fixed reference distributions.

#### Target definition and signal injection

The target network pair was selected independently of the observed age associations. To use a set of representative size, we selected the network pair whose number of edges was closest to the median across the 28 Yeo network pairs. VIS–VAN (638 edges) and VAN–FPN (660 edges) were equally close to the median of 649 edges. Alphabetical order of the original network-pair labels resolved the tie in favor of VAN–FPN (Table S7).

For each evaluation set, 66, 218, or 442 VAN–FPN edges were randomly selected for signal injection, corresponding to 10%, 33%, or 67% of the target set. The selected edges received a positive age partial-correlation shift of 0.03, 0.06, or 0.09. Given the PNC sample size, the null standard deviation of a single-edge partial correlation was approximately 0.03. The three injected effects therefore corresponded approximately to one, two, and three null standard deviations. The full 3 × 3 design varied both the proportion of affected edges and the magnitude of their effects. The same evaluation procedure was used for MSN and FC.

The injected effect was combined with the existing null association on the Fisher *z* scale. For null partial correlation *r*_0_ and injected effect *Δr*,

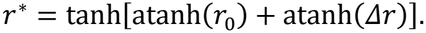

This procedure added a controlled association signal while retaining the variation already present in each empirical null map. After injection, all 19,900 edges were reranked and the ES was recomputed for all 28 sets.

#### Performance measures

Each network pair was evaluated against its own 4,999-draw null distribution. Benjamini–Hochberg correction was applied across the 28 pair-specific *P* values within each evaluation iteration. Under the complete null, the primary endpoint was the probability of at least one corrected rejection among the 28 sets. Pair-specific raw false-positive rates were also calculated.

After signal injection, detection power was the proportion of iterations in which VAN–FPN showed positive enrichment at *q* ≤ 0.05. Raw positive detection and wrong-direction corrected detection were secondary endpoints. In the injection experiments, discoveries outside the injected pair were counted as false discoveries relative to the known signal support. In each iteration, *V* was the number of such discoveries and *R* was the total number of discoveries. The empirical false discovery rate was the mean of *V*/max(*R*, 1) across the 1,000 replicates for each injection condition. To assess lower-tail P-value calibration, we pooled uncorrected P values across the 28 network pairs and complete-null replicates within each modality and compared their empirical cumulative distributions with the uniform-null expectation over the range 0–0.10.

Leading-edge precision, recall, and F1 were defined directly against the injected edges. Primary localization summaries were calculated among iterations in which the target showed corrected positive enrichment. Unconditional summaries retained all iterations and assigned zero to precision, recall, and F1 when the target was not detected. Wilson 95% confidence intervals were used for individual proportions. For differences in detection power between modalities, paired iterations were resampled. For empirical false discovery rates, iteration-level false-discovery proportions were resampled within each modality and condition.

For FC, we compared LENS with three within-set summaries of the signed edgewise partial correlations. Those were mean, median, and the correlation with the largest absolute value, retaining its sign (i.e., signed max). All four statistics used the same 1,000 evaluation maps and the same injected edges in each condition. Each statistic was calibrated against its own set-specific, same-sign permutation distribution, and BH correction was applied across the 28 sets separately for each statistic and replicate.

### Empirical case studies

Three empirical case studies illustrated how LENS can be applied across different edge-set definitions and imaging modalities. These included age-related human functional connectivity using canonical network sets, PET-defined molecular edge sets, and structural-connectivity-defined edge classes in the larval zebrafish connectome.

#### Case study 1: Age-related functional connectivity

LENS was used to characterize the network organization of age-related FC associations in five cohorts including the Healthy Brain Network (HBN; Alexander et al., 2017), Philadelphia Neurodevelopmental Cohort (PNC; Satterthwaite et al., 2014), Nathan Kline Institute–Rockland Sample (NKI-RS; Nooner et al., 2012), Brazilian High Risk Cohort Study for Childhood Psychiatric Disorders (BHRC; Salum et al., 2015), and developmental Chinese Color Nest Project (devCCNP; Liu et al., 2021; Fan et al., 2023). FC models adjusted for sex, site, weighted mean framewise displacement, and the natural logarithm of total retained scan duration in seconds. Within each cohort, age and both continuous covariates were standardized before model fitting. Edgewise age associations were expressed as partial correlations. Statistical significance was assessed using 5,000 Freedman–Lane permutations restricted within study sites for each cohort. Within each age–FC analysis, all edges were ranked by their signed age association. LENS was applied to the 28 Yeo network-pair sets, and *e*mpirical *P* values were adjusted across the 28 sets, with significant enrichment defined as *q* ≤ 0.05. For enriched network pairs, leading-edge analysis identified the edges that contributed to the observed enrichment. Sensitivity analyses were performed at 100 and 300 nodes. We repeated these analyses for MSN, including the resolution-sensitivity analyses, and report the results in the Supplementary Information.

In exploratory comparisons conditional on the observed discoveries, we counted shared leading edges within the same parent network pair. The reference model draws two independent, uniform subsets without replacement, fixing both sizes to the observed leading-edge counts. A one-sided hypergeometric test gave the probability of observing at least the recorded overlap. The FC comparisons included network pairs with significant same-direction enrichment in at least three cohorts. No MSN pair met this criterion, so we examined pairs with same-direction enrichment in two cohorts. BH correction was applied separately to the six FC and three MSN comparisons.

#### Case study 2: PET-defined molecular edge sets

We tested 19 molecular edge sets derived from human PET maps to examine whether age associations with MSN and FC were concentrated among connections linking regions with high abundance of the same receptor or transporter (Hansen et al., 2022; Markello et al., 2022). Figures 5 and S6 display seven targets spanning five transmitter systems: dopamine D1 and D2 receptors, norepinephrine transporter (NET), 5-HT1A, 5-HT2A, GABAᴀ, and mGluR5.

PET maps were obtained through neuromaps, and the surface representation was retained when both surface and volumetric versions of a map were available. Maps were aligned to fsaverage 10k, negative vertex values were set to zero, and values were averaged within cortical parcels at each Schaefer resolution. Each study-level parcel map was min–max scaled to [0, 1] before maps of the same target were averaged with weights proportional to source sample size. Following a previous spatial-overlap analysis (Morey et al., 2024), we selected the highest quintile of parcels for each map (40 of 200 parcels in the primary analysis). Each set comprised all 780 undirected edges joining the selected parcels. The edge sets could overlap across targets. The source data give the annotation IDs, tracers, source references, sample sizes, native spaces, parcel vectors, and selected nodes (Supplementary Data 1, Tables S23–S25).

The same molecular edge sets were tested against cohort-specific age–MSN and age–FC rankings using 5,000 within-site Freedman–Lane permutations. MSN models adjusted for sex, site, eTIV and total Euler number. FC models used the covariates in case study 1. Benjamini–Hochberg correction was applied across all 19 targets separately for each cohort, modality, resolution and threshold. For MSN, we assessed sensitivity to parcel selection (top 20% or 10%) at 100, 200 and 300 parcels. For FC, the two thresholds were compared at 200 parcels where inputs matched (SI6).

#### Case study 3: Structural reciprocity in the zebrafish connectome

To test LENS with a different species, measurement modality, and edge-set definition, we analyzed public larval zebrafish calcium-imaging and structural-connectivity data from Légaré et al. (2025). The analysis used baseline spontaneous activity from 22 larvae across 62 anatomical regions, yielding 1,891 unique undirected FC edges. Three regions from the original 65-region atlas were excluded because they lacked valid signals in the common dataset. Baseline FC was derived from the first 600 frames of the spontaneous recording, following the original processing workflow. Cellular fluorescence was converted to Δ*F*/*F*using a Gaussian-smoothed minimum-filter baseline, averaged within each anatomical region, and temporally smoothed with a Gaussian filter (*σ* = 2 frames). Pairwise Pearson correlations between regional time series were then calculated for each larva and Fisher *r*-to-*z* transformed. This study reanalyzed released recordings and structural data. No new animal experiments were performed.

The directed structural-connectivity matrix derived by Légaré et al. (2025) was constructed from single-neuron morphological reconstructions registered to the mapZebrain atlas, with regional connection weights based on neurite terminal counts as putative synaptic connections. We used this matrix to classify each undirected region pair according to the presence and direction of direct structural connectivity. Reciprocal direct SC was defined when positive structural connections were present in both directions, unidirectional direct SC when a positive connection was present in only one direction, and no direct SC when neither direction showed a positive connection. These three mutually exclusive classes contained 793, 676, and 422 edges, respectively. Because the classes were defined entirely from structural connectivity, their membership was independent of the FC associations tested by LENS.

For each FC edge, a one-sample *t* statistic across the 22 larvae summarized whether mean Fisher-*z* connectivity differed from zero. All 1,891 signed statistics were ranked and tested with LENS. Statistical significance was assessed using 10,000 sign-flip permutations. Under the null hypothesis of no systematic FC across larvae, subject-level sign flipping provides a valid one-sample randomization when the distribution of the subject-level connectome vectors is symmetric about zero (Nichols & Holmes, 2002; Winkler et al., 2014). In each permutation, a single sign was randomly assigned to each larva and applied jointly to all of its edges, preserving the dependence among edges within that larva. This analysis treats larvae as independent sampling units. It assesses the concentration of one-sample t statistics in each structural class against the joint zero-FC reference. The paired analyses below address differences in class-mean FC within larvae. Empirical P values were adjusted across the three structural classes using the Benjamini–Hochberg procedure. As a complementary analysis following the structural comparisons examined by Légaré et al. (2025), FC was averaged within each structural class for each larva. Class-level FC was then compared between reciprocal and unidirectional edges and between unidirectional and structurally unconnected edges using paired, two-sided Wilcoxon signed-rank tests, with Holm correction across the two comparisons.

## Results

### Generative simulations

#### Target rejection rates remained close to 5% under both simulation scenarios

Across the nine complete-null conditions, spanning three sample sizes and three levels of edge dependence, the false-positive rate for the prespecified M0–M1 target ranged from 4.38% to 5.48% with an average of 5.01%. Across the nine conditions under the shared-node alternative, rejection rates for the unaffected target ranged from 3.94% to 4.80% (Table S1). Figure 2A shows the results for the medium level of cross-edge dependence. The resulting cross-edge dependence patterns across sample sizes and dependence levels are shown in Figure S1 (Table S6).

**Figure 2.**
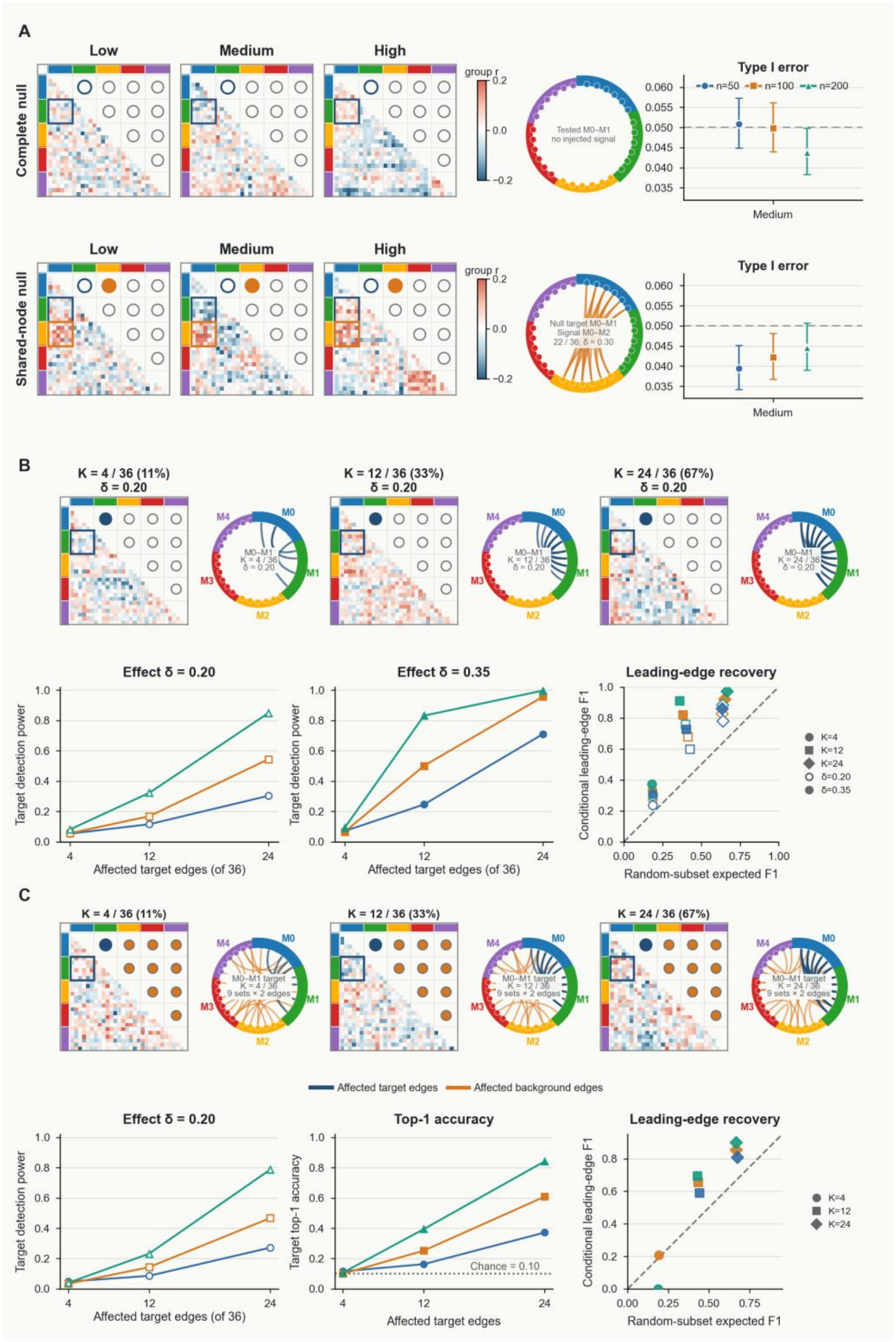
Generative simulations of false-positive control, network detection, and leading-edge recovery. A: Complete-null and shared-node partial-null designs. Representative matrices show the point-biserial correlation (r) between group membership and connectivity at each edge under low, medium, and high dependence. Circles mark module-pair sets. For the LENS tests, edges were ranked by Hedges’ g and weighted by |g|. The target set M0–M1 remains null in both designs. In the partial-null design, 22 of the 36 M0–M2 edges have a positive effect (δ = 0.30). Right-hand estimates show the proportion of replicates in which M0–M1 was rejected at unadjusted P ≤ 0.05 under medium dependence (5,000 replicates per condition, exact 95% binomial confidence intervals). B: Single-target signal injection and detection power at δ = 0.20 or 0.35. Power is the proportion of replicates in which the target reaches unadjusted P ≤ 0.05. Leading-edge F1 is evaluated in those replicates and compared with the expected F1 of a size-matched random subset. C: Multi-network prioritization with two affected edges in each of nine background sets. The plots show target detection power at unadjusted P ≤ 0.05, the probability that the target ranks first, and leading-edge F1. In this panel, F1 is evaluated only in replicates in which the target reaches Benjamini–Hochberg-adjusted q ≤ 0.05 across the ten candidate sets. Colors denote 50, 100, or 200 participants per group. Power experiments used 1,000 replicates per condition and 999 permutations per replicate. Source data are provided in Tables S1–S3 and S5.

#### Detection and leading-edge recovery increased with signal density, effect magnitude, and sample size

In the single-target experiment, detection power increased with the number of affected edges, effect magnitude, and sample size (Figure 2B, Table S2). With 50 participants per group and an edge effect of 0.20, power increased from 5.4% when 4 of the 36 target edges were affected to 30.3% when 24 edges were affected. Increasing the edge effect to 0.35 raised the corresponding power from 7.1% to 71.0%. For 24 affected edges, power increased further with sample size, reaching 54.4% and 95.6% with 100 participants per group and 84.8% and 99.6% with 200 participants per group at effect sizes of 0.20 and 0.35, respectively. By contrast, signals affecting only four edges remained difficult to detect, with power of 8.2% and 9.3% even at 200 participants per group.

The multi-network experiment showed a similar pattern (Figure 2C, Table S3). With 24 affected target edges, the probability of ranking first increased from 37.2% with 50 participants per group to 60.9% with 100 participants and 84.2% with 200 participants. At 200 participants per group, the mean target rank was 1.30 and the raw detection rate was 78.7%. Targets containing only four affected edges remained close to chance even at the largest sample size. In an additional symmetry control, when the target contained only two affected edges, its probability of ranking first remained near the 10% chance level across sample sizes (10.3%–10.7%).

Among detected single targets, leading-edge F1 exceeded the size-matched random expectation in all conditions (mean gain, 0.234). For example, with 200 participants per group, 12 affected edges, and an effect size of 0.35, mean F1 was 0.911 compared with a random expectation of 0.359 (Table S2). With multiple candidate networks, F1 exceeded expectation at all sample sizes for 12 or 24 affected target edges (Table S3). With 100 participants per group, the enrichment score matched the predominant sign in 72.8% of positive-majority and 73.1% of negative-majority replicates. Only 7 and 9 of 1,000 targets, respectively, survived BH correction. With balanced signs, 51.3% of scores were positive and no target survived correction (Table S4).

### PNC-informed semi-simulations

#### False-positive rates remained near the nominal level

Under the complete null, network-pair-specific uncorrected Type I error rates ranged from 3.8% to 6.7% for MSN and from 3.6% to 6.7% for FC (Figure 3C,D, Table S7). The pooled empirical distributions of uncorrected P values closely followed the uniform-null expectation over the range 0–0.10, supporting overall lower-tail calibration for both modalities (Figure 3F, Table S9). Under the complete null, the probability of at least one BH rejection across the 28 network pairs was 4.6% for MSN and 4.3% for FC (Figure 3E, Table S8).

**Figure 3.**
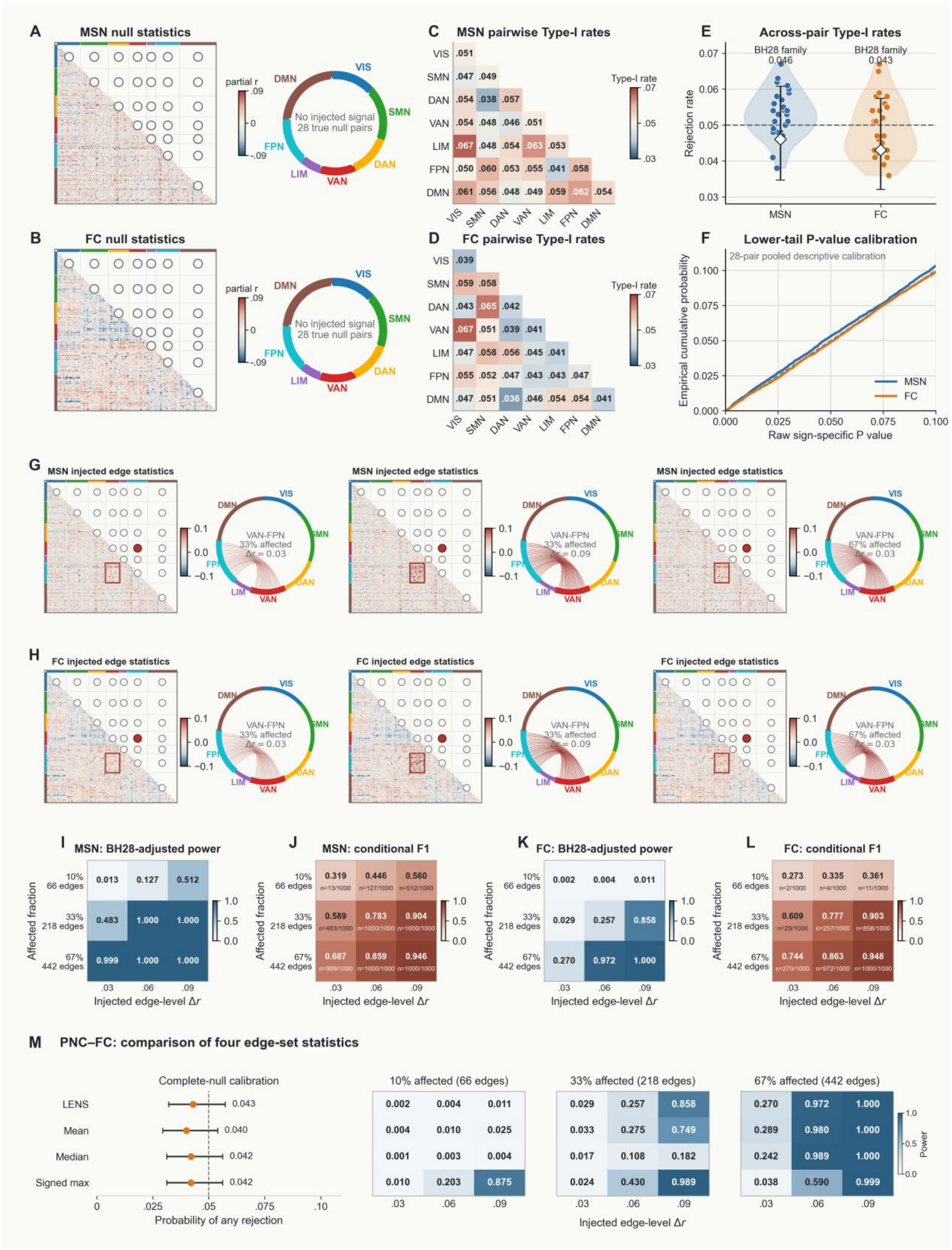
False-positive rates and signal recovery in PNC-informed semi-simulations. A,B: Representative permutation-derived null association profiles for MSN and FC from the same 1,144 PNC participants. **C,D:** Pair-specific raw false-positive rates across the 28 Yeo network-pair sets. E: Distribution of pair-specific rejection rates; diamonds and intervals indicate the probability of at least one BH-corrected discovery and its 95% Wilson confidence interval. **F:** Lower-tail distribution of empirical *P* values pooled across network pairs. **G,H:** Examples of matched signal injection into the VAN–FPN target edge set for MSN and FC. **I,K:** Power to detect the positively enriched target after Benjamini–Hochberg correction across the 28 network pairs (*q* ≤ 0.05). **J,L:** Leading-edge F1 among iterations in which the target was detected at *q* ≤ 0.05. Annotations indicate the number of target detections among 1,000 evaluation iterations. In I–L, rows vary the affected fraction (10%, 33%, and 67%), and columns vary the injected partial-correlation shift (0.03, 0.06, and 0.09). Reference ES distributions were constructed from 4,999 independent null associations. M: FC-only comparison of four edge-set statistics (Table S11). Left, probability of any BH rejection under the complete null (95% Wilson intervals, dashed line at 0.05). Right, positive VAN–FPN detection probability for the same 1,000 replicates. Signed max retains the sign of the edge with the largest absolute partial correlation. Figure S2 reports empirical false discovery rates and unconditional localization results. Source data are in Tables S7–S12.

#### Detection and leading-edge recovery varied with signal density and modality

Target-detection power after correction increased with both the proportion of affected edges and the injected effect size (Figure 3G–I,K, Table S10). Detection was consistently higher for MSN than for FC under weaker signal conditions. For example, when 33% of VAN–FPN edges were affected, power at shifts of 0.03, 0.06, and 0.09 was 48.3%, 100%, and 100% for MSN, compared with 2.9%, 25.7%, and 85.8% for FC. Both modalities approached complete detection under the strongest signal conditions.

At 33% and 67% signal density, mean F1 among detections was similar for MSN and FC (Figure 3J,L, Table S10). At 33% signal density and a shift of 0.06, mean F1 among detections was 0.783 for MSN (1,000 detections) and 0.777 for FC (257 detections). Assigning zero to missed targets gave mean F1 values of 0.783 and 0.200, respectively. With 67% affected edges and a shift of 0.09, conditional F1 values were 0.946 and 0.948. Across the signal grid, empirical false discovery rates remained between 3.99% and 5.19%, and no opposite-direction target detection survived multiple-comparison correction. Complete conditional and unconditional localization results are provided in Figure S2.

In the FC comparison, the probability of at least one BH rejection under the complete null ranged from 4.0% to 4.3% across the four statistics (Figure 3M, Table S11). At an injected shift of 0.06, power for the signed maximum was 20.3% when 10% of VAN–FPN edges were affected, compared with 0.4% for LENS, 1.0% for the mean, and 0.3% for the median. When 67% were affected at the same shift, power reached 97.2% for LENS, 98.0% for the mean, and 98.9% for the median, compared with 59.0% for the signed maximum. At 33% signal density and a shift of 0.09, detection probabilities were 85.8% for LENS, 74.9% for the mean, 18.2% for the median and 98.9% for the signed maximum. LENS also returned a data-dependent subset of contributing edges, with a mean F1 of 0.903 among the 858 detections (Table S10).

### Empirical case studies

#### Case study 1: Age-related FC enrichment identified reproducible network effects

At the 200-node resolution, LENS identified four significantly enriched FC sets in HBN, five in PNC, and three in NKI-RS, whereas none survived correction in BHRC or devCCNP (Figure 4, Table S14). DAN–VAN and within-VAN both had positive enrichment scores in all five cohorts and met the within-cohort BH threshold in HBN, PNC and NKI-RS (DAN–VAN NES = 2.296, 2.177 and 2.026, respectively, and within-VAN NES = 2.178, 2.121 and 2.013). Across the six comparisons among these three cohorts, observed Dice coefficients exceeded the corresponding size-matched expectations by 0.044–0.138 (Figure 4D, Table S19 and Supplementary Results, SI3). All six pairwise overlap tests survived multiple-comparison correction. Negative VAN–DMN enrichment was reproduced in HBN and PNC, whereas positive within-SMN enrichment was reproduced in PNC and NKI-RS. No network pair showed significant enrichment in the same direction across all five cohorts.

**Figure 4.**
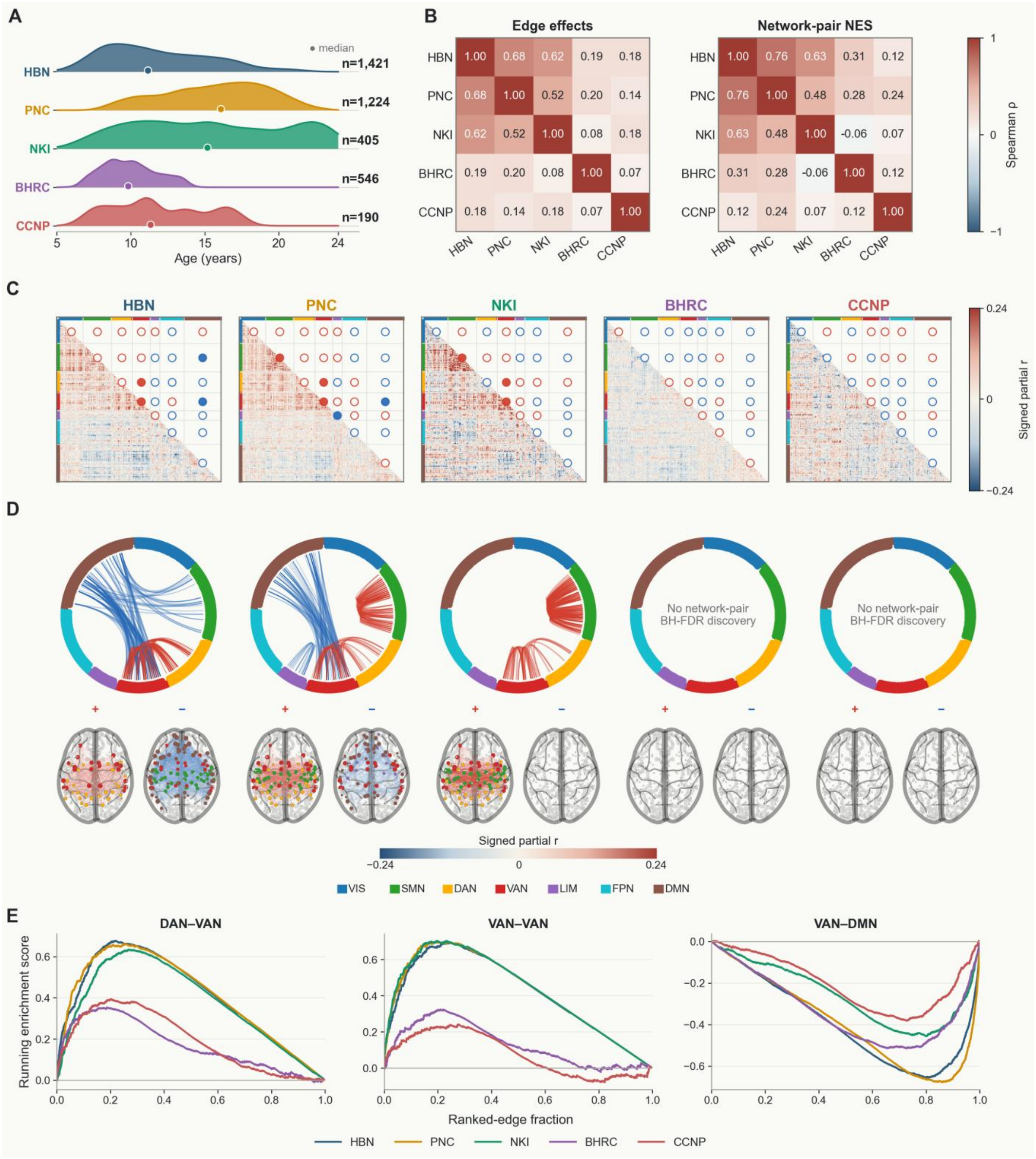
Age-related functional-connectivity enrichment across five developmental cohorts. A: Age distributions and sample sizes for the primary 200-node analysis; dots indicate medians. **B:** Cross-cohort Spearman correlations of edgewise age effects and network-pair NES. **C:** Lower triangles show signed age partial correlations; upper-triangle circles show network-pair enrichment direction, with filled symbols denoting *q* ≤ 0.05. **D:** Circular and anatomical views localize leading edges of corrected network-pair findings. Edge colors indicate signed partial *r*, and node colors indicate Yeo network membership. Circular plots show up to 120 leading edges per direction, ranked by absolute edge effect. Anatomical plots show all leading edges of the significant sets. For DAN–VAN and within-VAN, pairwise Dice coefficients in HBN, PNC and NKI-RS exceeded size-matched expectations by 0.044–0.138 (Table S19). **E:** Running-sum profiles for DAN–VAN, VAN–VAN, and VAN–DMN. HBN, PNC, NKI-RS, BHRC, and devCCNP are labeled HBN, PNC, NKI, BHRC, and CCNP in the figure. Inference uses 5,000 within-site Freedman–Lane permutations and correction across 28 network pairs. Resolution sensitivity is shown in Figure S3. Source data are in Tables S13, S14, S16 and S19–S22.

**Figure 5.**
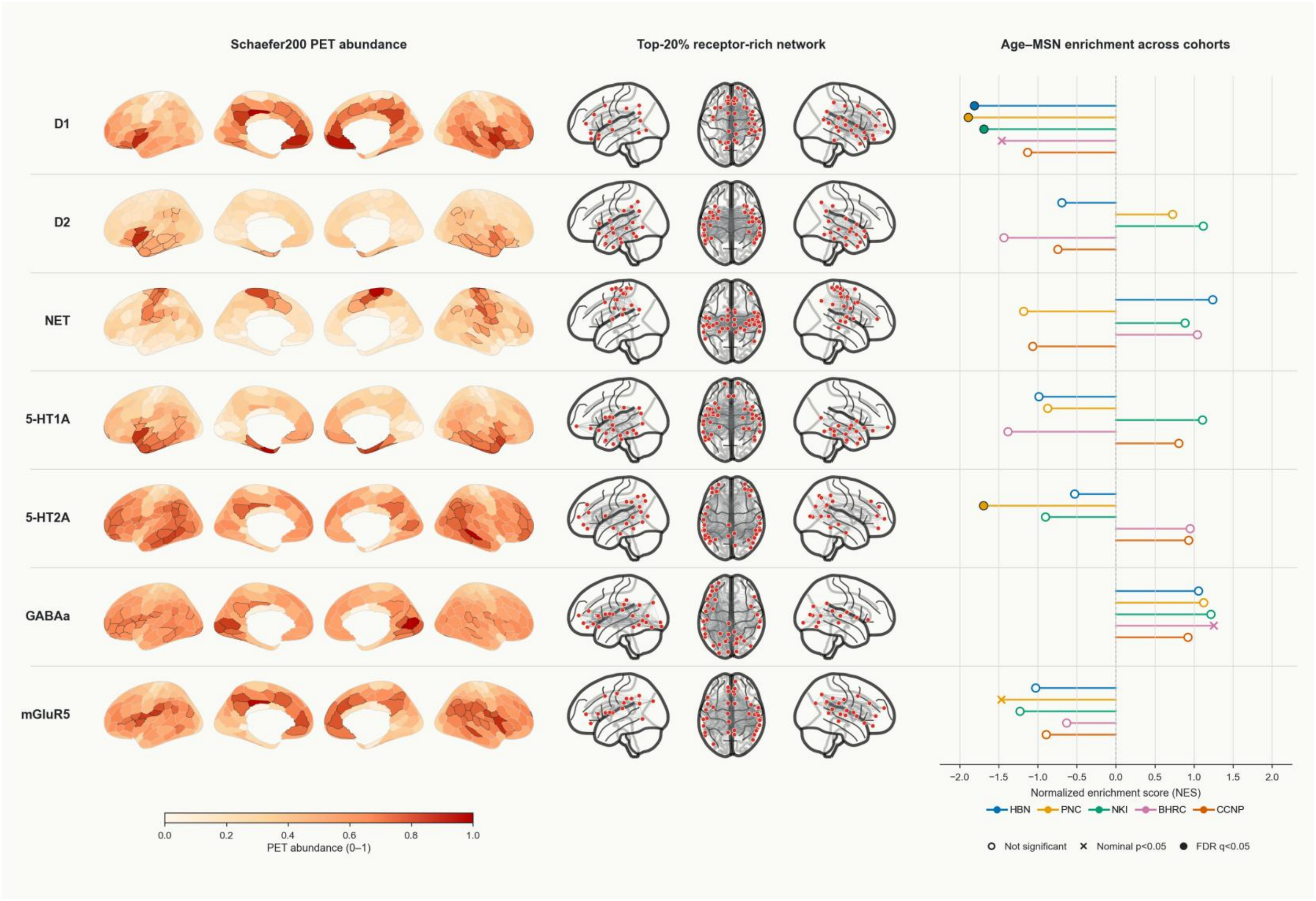
Age-related MSN enrichment in predefined PET receptor- and transporter-rich edge sets. Seven of the 19 tested PET targets are displayed: D1, D2, norepinephrine transporter (NET), 5-HT1A, 5-HT2A, GABA_A_, and mGluR5. **Left:** Processed Schaefer200 PET abundance in four cortical views; black outlines identify the 40 parcels with the highest abundance. **Middle:** The complete set of 780 undirected edges among those parcels, shown in three anatomical views. These are predefined hypothesis sets. **Right:** Cohort-specific age–MSN NES. Hollow circles denote *P* ≥ 0.05, crosses denote nominal *P* < 0.05 without corrected significance, and filled circles denote *q* < 0.05. BH correction covers all 19 tested targets within each cohort. MSN models adjust for sex, site, eTIV and total Euler number and use 5,000 within-site Freedman–Lane permutations. Figure S6 shows the corresponding FC analysis. Source data are in Tables S23–S26.

Cross-cohort agreement was strongest among HBN, PNC, and NKI-RS, with pairwise Spearman correlations of 0.52–0.68 for edgewise age effects and 0.48–0.76 for network-pair NES (Figure 4B, Table S16). Within-cohort NES profiles were correlated across the 100-, 200- and 300-node parcellations (Spearman *ρ* = 0.891–0.994), with directional agreement of 82.1%–92.9% (Table S17). Agreement between the mean NES profiles of HBN/PNC/NKI-RS and BHRC/devCCNP was weaker (Spearman ρ = 0.171, Table S18). The number of network pairs surviving multiple-comparison correction varied across resolutions (Figure S3, Table S15; Supplementary Results, SI3).

In the parallel MSN analyses, three network-pair effects replicated across two cohorts, but none replicated across three or more cohorts (Figure S4, Table S14; Supplementary Results, SI4). MSN enrichment profiles were also more sensitive to parcellation resolution than FC profiles (Figure S5, Table S17; Supplementary Results, SI5).

#### Case Study 2: D1-rich edges showed negative age–MSN enrichment in three cohorts

At 200 parcels, the set of connections linking regions in the highest quintile of dopamine D1 receptor binding had a negative NES in all five cohorts (Figure 5, Table S26). Enrichment survived BH correction across 19 targets in HBN (NES = −1.811, q = 0.00774), PNC (NES = −1.892, q = 0.00253) and NKI-RS (NES = −1.692, q = 0.0380). The D1 result was most robust in HBN and PNC. Across three atlas resolutions and two parcel-selection thresholds, negative enrichment survived correction in all six settings in HBN and five of six in PNC. In NKI-RS, the direction was consistent across settings, but only the primary analysis survived correction (Supplementary Results, SI6, Table S33). For age–FC, NET-rich edges showed positive enrichment in PNC and NKI-RS at the top-20% threshold. The direction persisted at the top-10% threshold, but neither result survived correction (Figure S6, Table S26).

#### Case study 3: Baseline FC and structural reciprocity in zebrafish

Reciprocal, unidirectional, and no-direct-SC edges comprised 41.9%, 35.7%, and 22.3% of the 1,891-edge connectome, respectively (Figure 6A, Table S29). Reciprocal edges were enriched at the upper end of the one-sample t ranking relative to the zero-FC sign-flip reference (NES = 2.257, q = 0.00060, Figure 6C, Table S29). A separate paired analysis across 22 larvae showed higher mean Fisher-z connectivity for reciprocal than for unidirectional edges (0.735 versus 0.431) and for unidirectional than for no-direct-SC edges (0.431 versus 0.284). Holm-adjusted P values were 9.54 × 10⁻⁷ and 1.43 × 10⁻⁶, respectively (Figure 6B, Tables S27–S29). The peak at rank 629 identified 494 of the 793 reciprocal edges (62.3%). These edges connected 54 of the 62 retained regions (Tables S29 and S31). Neither unidirectional edges (NES = −0.618, q = 0.874) nor no-direct-SC edges (NES = −1.144, q = 0.549) showed significant enrichment under the zero-FC reference. Across the connectome, 1,882 of 1,891 t statistics were positive (Table S30). A negative NES indicates concentration at lower ranks and need not imply negative FC.

**Figure 6.**
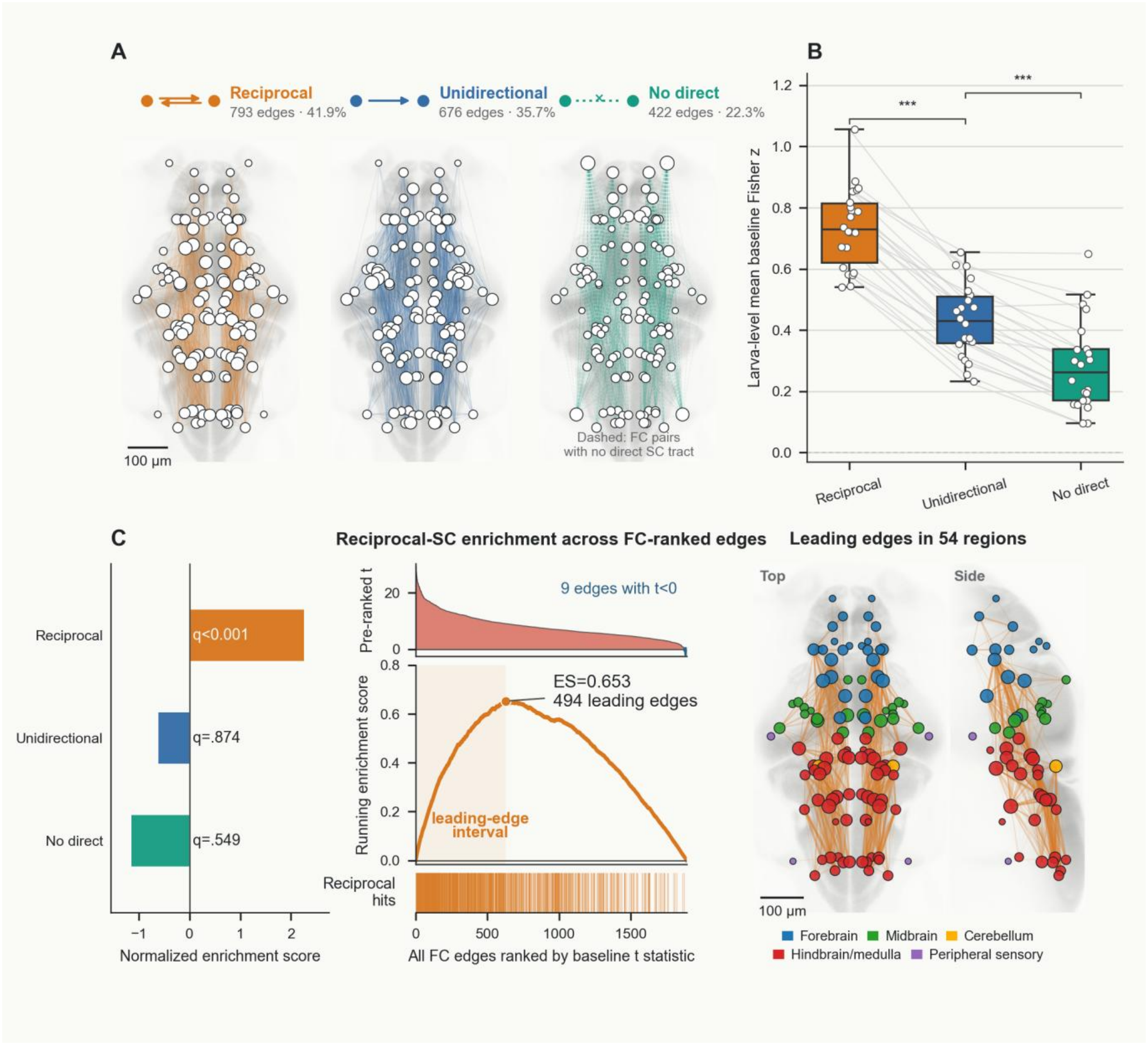
Structural reciprocity and baseline functional-connectivity enrichment in zebrafish. A: Independent structural-connectivity annotations partition 1,891 FC edges among 62 nodes into reciprocal direct SC (793 edges), unidirectional direct SC (676 edges), and no direct SC (422 edges). Dashed lines denote FC pairs without a direct tract in the structural atlas. **B:** Mean baseline Fisher-*z* FC within each class for 22 larvae; gray lines join repeated measurements from the same larva. Boxes show medians and interquartile ranges, with whiskers extending to values within 1.5 interquartile ranges. Adjacent-class comparisons use paired, two-sided Wilcoxon signed-rank tests with Holm correction; *P* < 0.001 **. C**: Left, class NES and corrected q values relative to the whole-connectome zero-FC sign-flip reference. Middle, all edges ranked by baseline one-sample *t*, the reciprocal-SC running sum, and reciprocal-set member positions. The peak (ES = 0.653) defines 494 leading edges. Right, top and side anatomical views of the 54 regions connected by these leading edges; node colors denote anatomical divisions. Inference uses 10,000 whole-connectome sign flips across larvae. Scale bars, 100 *μ*m. Source data are in Tables S27–S32.

## Discussion

In generative simulations, complete-null false-positive rates remained close to the nominal level, while detection improved with increasing signal density, effect magnitude, and sample size; in the single-target simulations, leading-edge F1 exceeded the size-matched random expectation in all conditions. PNC-informed semi-simulations showed similar false-positive control under empirical connectome structure and further demonstrated that detection sensitivity can differ across modalities but localization accuracy is comparable after detection. In three of the five developmental cohorts, LENS identified reproducible age-related FC enrichment involving DAN–VAN and within-VAN connections, with 6.1%–20.2% more shared leading edges than expected for size-matched subsets within each network pair. The framework also generalized to alternative edge-set definitions, identifying negative age–MSN enrichment among D1-rich connections in three cohorts and concentration of reciprocal structural connections near the positive end of the zebrafish baseline t ranking.

LENS targets a different level of inference from edgewise testing or component-based methods (e.g., NBS). Edgewise analyses identify individual connections that survive connectome-wide correction, whereas NBS tests whether suprathreshold edges form unusually large connected components (Zalesky et al., 2010). Predefined-set approaches instead test whether association signals are concentrated within anatomically or biologically specified classes of edges, typically using summary statistics such as counts or means (Noble & Scheinost, 2020; Li et al., 2024). In contrast, LENS uses a weighted running-sum statistic over the complete signed edge ranking, testing whether members of a predefined set accumulate toward one end of the ranking relative to all other edges. This rank-based formulation captures coordinated set-level shifts without requiring an edgewise significance threshold. Ranked enrichment has previously been introduced to neuroimaging through NEST, which applies a related framework to regional or vertexwise brain maps (Weinstein et al., 2024). LENS extends this principle to connectome edges and further identifies the leading-edge connections that drive significant set-level enrichment. Large-scale brain-wide association studies have shown that such effects can be difficult to detect at the individual-edge level without substantial sample sizes (Marek et al., 2022; Kang et al., 2024). When such small effects are distributed across a predefined edge set, LENS can provide set-level inference by combining their coordinated shifts in the global ranking.

We evaluated false-positive rates under the complete null and rejection of the unaffected target under a shared-node alternative. The simulation results clarify the type of signal that LENS is designed to detect. Because LENS evaluates where set members fall within the full edge ranking, detection improves when more edges in the set show effects in the same direction. If only a few edges are affected, their influence can be diluted by the unaffected edges in the same set. In the PNC–FC comparison, the signed maximum was more sensitive when the injected shift was confined to 10% of target edges. At the moderate shift of 0.06, LENS, the mean, and the median all had higher power than the signed maximum when 67% of edges were affected (Figure 3M, Table S11). The PNC-informed simulations further showed that detection depends on the background structure of the connectome data, with MSN showing greater power than FC under weaker signal conditions despite the same injected effect. This likely reflects differences in the empirical distribution of edgewise associations, which determine how strongly the injected target edges stand out in the full ranking. Thus, power depends on both the injected effect and the background distribution of edgewise statistics. In the single-target simulations, leading-edge F1 exceeded the size-matched random expectation in every condition (Table S2). The stability of this localized subnetwork can then be assessed using external datasets or bootstrap resampling. For example, in the age-related FC analysis, DAN–VAN and within-VAN enrichment replicated across three cohorts, and the corresponding leading-edge connections showed greater cross-cohort overlap than expected from size-matched random subsets. The overlap benchmark conditions on set size and network-pair membership.

LENS is particularly useful for studies that aim both to evaluate a prespecified edge set and to characterize the connections contributing to its enrichment. Our case study showed that the age-related FC results from case study 1 were most consistent for connections involving the dorsal and ventral attention networks. Positive DAN–VAN and within-VAN enrichment was reproduced in HBN, PNC, and NKI-RS, while negative VAN–DMN enrichment was observed in HBN and PNC and positive within-SMN enrichment in PNC and NKI-RS. These findings are consistent with broader evidence that functional connectivity changes across childhood and adolescence are organized along large-scale sensorimotor and association-system axes (Luo et al., 2024). More specifically, the present results suggest that age-related FC changes are concentrated within and between particular large-scale systems, especially connections involving the dorsal and ventral attention networks. Importantly, the leading-edge connections underlying the replicated DAN–VAN and within-VAN effects also overlapped across HBN, PNC, and NKI-RS, supporting the utility of LENS for localizing the connections contributing to these effects. BHRC and devCCNP showed no network pairs that survived correction, and their edgewise and network-level age-association profiles were less similar to those of HBN, PNC, and NKI-RS. Differences in sample size, age distribution, acquisition, and population characteristics may contribute to cross-cohort variation in brain-wide association estimates (Marek et al., 2022; Kang et al., 2024). Nevertheless, NES profiles were consistent across the 100-, 200-, and 300-node parcellations, suggesting that the overall pattern of network enrichment was relatively stable to atlas resolution. Supplementary MSN analyses showed a less consistent cross-cohort pattern than FC. The difference in cross-cohort consistency may stem from the distinct properties captured by the two measures, as MSN characterizes similarity in regional morphometric profiles whereas FC characterizes temporal coupling between regions (Sebenius et al., 2023, 2025; Dorfschmidt et al., 2024).

Molecular annotations provide a complementary way to define edge sets beyond canonical functional networks. Cortical neurotransmitter distributions covary with functional, structural, and cytoarchitectonic organization (Hansen et al., 2022; Froudist-Walsh et al., 2023). In three cohorts, connections linking regions with high dopamine D1 receptor binding were enriched toward the negative end of the age–MSN ranking. Older participants therefore tended to have less similar morphometric profiles across these regions. This pattern was robust to changes in atlas resolution and parcel selection in HBN and largely so in PNC. Previous work has shown that morphometric similarity decreases across much of the neocortex during adolescence but increases in several paralimbic regions (Dorfschmidt et al., 2024). Regional trajectories of cortical thickness also covary with the spatial distribution of dopaminergic receptors (Lotter et al., 2024). Our analysis extends this regional perspective to pairs of cortical areas. Because the D1 map came from an independent PET sample (Kaller et al., 2017), the enrichment describes a spatial correspondence. The role of D1 signaling in morphological differentiation remains an open question.

The zebrafish analysis illustrates how anatomical wiring patterns can define edge sets for investigating structure–function relationships. Reciprocal connections provide a potential substrate for bidirectional interactions, which may help explain the higher class-mean FC observed in the paired comparisons. This interpretation is consistent with the broader link between structural architecture and functional network organization described by Légaré et al. (2025). Leading-edge localization identifies which reciprocal connections contribute to the enrichment. Follow-up studies could focus on these connections to examine how bidirectional signaling supports coordinated activity. Alongside the human analyses, this application illustrates how edge sets defined by different biological properties can be studied within the proposed statistical framework.

## Conclusion

LENS tests for enrichment in predefined connectome edge sets and identifies the connections contributing to that enrichment. Simulations showed false-positive control under the tested null conditions and sensitivity to distributed effects within edge sets. In developmental FC analyses, enrichment involving the dorsal and ventral attention networks replicated across three cohorts, with overlapping leading-edge connections. The PET and zebrafish analyses illustrated how molecular maps and anatomical wiring patterns can also be used to define edge sets. Together, these findings suggest that LENS provides a common framework for examining how connectome effects are organized across biologically defined sets of connections.

## Data availability

The human imaging derivatives are available through Reproducible Brain Charts (https://reprobrainchart.github.io/docs/get_data). The PET annotations are available through neuromaps (https://github.com/netneurolab/neuromaps). The zebrafish data are available from Borealis (https://doi.org/10.5683/SP3/IIVGOB, version 1.1, CC BY 4.0). Supplementary Data 1 (Tables S1–S32) provides the numerical results for Figures 2–6 and S1–S6.

## Code availability

The LENS method is implemented in the MIT-licensed Python package conlens (https://github.com/zh1peng/conlens). The code used in this study will be made available on GitHub upon acceptance of the manuscript.

## CRediT authorship contribution statement

Zhipeng Cao: Writing – original draft, Conceptualization, Methodology, Formal analysis, Writing – review & editing, Visualization, Supervision, Funding acquisition.

## Declaration of Generative AI and AI-assisted technologies in the writing process

During manuscript preparation, the author used a large language model to refine and proofread the text and broaden the literature search. The author reviewed and edited all AI-generated content as needed and takes full responsibility for the content of this publication.

## References

Alexander, L. M., Escalera, J., Ai, L., Andreotti, C., Febre, K., Mangone, A., et al. (2017). An open resource for transdiagnostic research in pediatric mental health and learning disorders. Scientific Data, 4, 170181. 10.1038/sdata.2017.181

Benjamini, Y., & Hochberg, Y. (1995). Controlling the false discovery rate: A practical and powerful approach to multiple testing. Journal of the Royal Statistical Society: Series B, 57, 289–300. 10.1111/j.2517-6161.1995.tb02031.x

Dorfschmidt, L., Váša, F., White, S. R., Romero-García, R., Kitzbichler, M. G., Alexander-Bloch, A., et al. (2024). Human adolescent brain similarity development is different for paralimbic versus neocortical zones. Proceedings of the National Academy of Sciences of the United States of America, 121, e2314074121. 10.1073/pnas.2314074121

Eggebrecht, A. T., Elison, J. T., Feczko, E., Todorov, A., Wolff, J. J., Kandala, S., et al. (2017). Joint attention and brain functional connectivity in infants and toddlers. Cerebral Cortex, 27, 1709–1720. 10.1093/cercor/bhw403

Esteban, O., Markiewicz, C. J., Blair, R. W., Moodie, C. A., Isik, A. I., Erramuzpe, A., et al. (2019). fMRIPrep: A robust preprocessing pipeline for functional MRI. Nature Methods, 16, 111–116. 10.1038/s41592-018-0235-4

Fan, X.-R., Wang, Y.-S., Chang, D., et al. (2023). A longitudinal resource for population neuroscience of school-age children and adolescents in China. Scientific Data, 10, 545. 10.1038/s41597-023-02377-8

Finn, E. S., Shen, X., Scheinost, D., Rosenberg, M. D., Huang, J., Chun, M. M., Papademetris, X., & Constable, R. T. (2015). Functional connectome fingerprinting: Identifying individuals using patterns of brain connectivity. Nature Neuroscience, 18, 1664–1671. 10.1038/nn.4135

Fischl, B. (2012). FreeSurfer. NeuroImage, 62, 774–781. 10.1016/j.neuroimage.2012.01.021

Freedman, D., & Lane, D. (1983). A nonstochastic interpretation of reported significance levels. Journal of Business & Economic Statistics, 1, 292–298. 10.1080/07350015.1983.10509354

Froudist-Walsh, S., Xu, T., Niu, M., Rapan, L., Zhao, L., Margulies, D. S., Zilles, K., Wang, X.-J., & Palomero-Gallagher, N. (2023). Gradients of neurotransmitter receptor expression in the macaque cortex. Nature Neuroscience, 26, 1281–1294. 10.1038/s41593-023-01351-2

Gordon, E. M., Laumann, T. O., Adeyemo, B., Huckins, J. F., Kelley, W. M., & Petersen, S. E. (2016). Generation and evaluation of a cortical area parcellation from resting-state correlations. Cerebral Cortex, 26, 288–303. 10.1093/cercor/bhu239

Hagmann, P., Cammoun, L., Gigandet, X., Meuli, R., Honey, C. J., Wedeen, V. J., & Sporns, O. (2008). Mapping the structural core of human cerebral cortex. PLoS Biology, 6, e159. 10.1371/journal.pbio.0060159

Hansen, J. Y., Shafiei, G., Markello, R. D., Smart, K., Cox, S. M. L., Nørgaard, M., et al. (2022). Mapping neurotransmitter systems to the structural and functional organization of the human neocortex. Nature Neuroscience, 25, 1569–1581. 10.1038/s41593-022-01186-3

Ji, J. L., Spronk, M., Kulkarni, K., Repovš, G., Anticevic, A., & Cole, M. W. (2019). Mapping the human brain’s cortical-subcortical functional network organization. NeuroImage, 185, 35–57. 10.1016/j.neuroimage.2018.10.006

Kaller, S., Rullmann, M., Patt, M., Becker, G.-A., Luthardt, J., Girbardt, J., et al. (2017). Test-retest measurements of dopamine D1-type receptors using simultaneous PET/MRI imaging. European Journal of Nuclear Medicine and Molecular Imaging, 44, 1025–1032. 10.1007/s00259-017-3645-0

Kang, K., Seidlitz, J., Bethlehem, R. A. I., et al. (2024). Study design features increase replicability in brain-wide association studies. Nature, 636, 719–727. 10.1038/s41586-024-08260-9

Khatri, P., Sirota, M., & Butte, A. J. (2012). Ten years of pathway analysis: Current approaches and outstanding challenges. PLoS Computational Biology, 8, e1002375. 10.1371/journal.pcbi.1002375

Légaré, A., Lemieux, M., Boily, V., Poulin, S., Légaré, A., Desrosiers, P., & De Koninck, P. (2025). Structural and genetic determinants of zebrafish functional brain networks. Science Advances, 11, eadv7576. 10.1126/sciadv.adv7576

Li, J., Segel, A., Feng, X., Tu, J. C., Eck, A., King, K. T., et al. (2024). Network-level enrichment provides a framework for biological interpretation of machine learning results. Network Neuroscience, 8, 762–790. 10.1162/netn_a_00383

Liu, S., Wang, Y.-S., Zhang, Q., Zhou, Q., Cao, L.-Z., Jiang, C., et al. (2021). Chinese Color Nest Project: An accelerated longitudinal brain–mind cohort. Developmental Cognitive Neuroscience, 52, 101020. 10.1016/j.dcn.2021.101020

Lotter, L. D., Saberi, A., Hansen, J. Y., Misic, B., Paquola, C., Barker, G. J., et al. (2024). Regional patterns of human cortex development correlate with underlying neurobiology. Nature Communications, 15, 7987. 10.1038/s41467-024-52366-7

Luo, A. C., Sydnor, V. J., Pines, A., Larsen, B., Alexander-Bloch, A. F., Cieslak, M., et al. (2024). Functional connectivity development along the sensorimotor-association axis enhances the cortical hierarchy. Nature Communications, 15, 3511. 10.1038/s41467-024-47748-w

Marek, S., Tervo-Clemmens, B., Calabro, F. J., Montez, D. F., Kay, B. P., Hatoum, A. S., et al. (2022). Reproducible brain-wide association studies require thousands of individuals. Nature, 603, 654–660. 10.1038/s41586-022-04492-9

Markello, R. D., Hansen, J. Y., Liu, Z.-Q., Bazinet, V., Shafiei, G., Suárez, L. E., et al. (2022). neuromaps: Structural and functional interpretation of brain maps. Nature Methods, 19, 1472–1479. 10.1038/s41592-022-01625-w

Mehta, K., Salo, T., Madison, T. J., Adebimpe, A., Bassett, D. S., Bertolero, M., et al. (2024). XCP-D: A robust pipeline for the post-processing of fMRI data. Imaging Neuroscience, 2, 1–26. 10.1162/imag_a_00257

Meunier, D., Lambiotte, R., & Bullmore, E. T. (2010). Modular and hierarchically modular organization of brain networks. Frontiers in Neuroscience, 4, 200. 10.3389/fnins.2010.00200

Morey, R. A., Zheng, Y., Bayly, H., Sun, D., Garrett, M. E., Gasperi, M., et al. (2024). Genomic structural equation modeling reveals latent phenotypes in the human cortex with distinct genetic architecture. Translational Psychiatry, 14, 451. 10.1038/s41398-024-03152-y

Nichols, T. E., & Holmes, A. P. (2002). Nonparametric permutation tests for functional neuroimaging: A primer with examples. Human Brain Mapping, 15(1), 1–25.

Noble, S., & Scheinost, D. (2020). The constrained network-based statistic: A new level of inference for neuroimaging. In Medical Image Computing and Computer Assisted Intervention – MICCAI 2020 (Lecture Notes in Computer Science, Vol. 12267, pp. 458–468). Springer. 10.1007/978-3-030-59728-3_45

Nooner, K. B., Colcombe, S. J., Tobe, R. H., Mennes, M., Benedict, M. M., Moreno, A. L., et al. (2012). The NKI-Rockland Sample: A model for accelerating the pace of discovery science in psychiatry. Frontiers in Neuroscience, 6, 152. 10.3389/fnins.2012.00152

Phipson, B., & Smyth, G. K. (2010). Permutation P-values should never be zero: Calculating exact P-values when permutations are randomly drawn. Statistical Applications in Genetics and Molecular Biology, 9, Article 39. 10.2202/1544-6115.1585

Power, J. D., Cohen, A. L., Nelson, S. M., Wig, G. S., Barnes, K. A., Church, J. A., et al. (2011). Functional network organization of the human brain. Neuron, 72, 665–678. 10.1016/j.neuron.2011.09.006

Salum, G. A., Gadelha, A., Pan, P. M., Moriyama, T. S., Graeff-Martins, A. S., Tamanaha, A. C., et al. (2015). High risk cohort study for psychiatric disorders in childhood: Rationale, design, methods and preliminary results. International Journal of Methods in Psychiatric Research, 24, 58–73. 10.1002/mpr.1459

Satterthwaite, T. D., Elliott, M. A., Ruparel, K., Loughead, J., Prabhakaran, K., Calkins, M. E., et al. (2014). Neuroimaging of the Philadelphia Neurodevelopmental Cohort. NeuroImage, 86, 544–553. 10.1016/j.neuroimage.2013.07.064

Schaefer, A., Kong, R., Gordon, E. M., Laumann, T. O., Zuo, X.-N., Holmes, A. J., et al. (2018). Local-global parcellation of the human cerebral cortex from intrinsic functional connectivity MRI. Cerebral Cortex, 28, 3095–3114. 10.1093/cercor/bhx179

Sebenius, I., Dorfschmidt, L., Seidlitz, J., Alexander-Bloch, A. F., Morgan, S. E., & Bullmore, E. T. (2025). Structural MRI of brain similarity networks. Nature Reviews Neuroscience, 26, 42–59. 10.1038/s41583-024-00882-2

Sebenius, I., Seidlitz, J., Warrier, V., Bethlehem, R. A. I., Alexander-Bloch, A., Mallard, T. T., et al. (2023). Robust estimation of cortical similarity networks from brain MRI. Nature Neuroscience, 26, 1461–1471. 10.1038/s41593-023-01376-7

Seidlitz, J., Váša, F., Shinn, M., Romero-Garcia, R., Whitaker, K. J., Vértes, P. E., et al. (2018). Morphometric similarity networks detect microscale cortical organization and predict inter-individual cognitive variation. Neuron, 97, 231–247.e7. 10.1016/j.neuron.2017.11.039

Shafiei, G., Esper, N. B., Hoffmann, M. S., Ai, L., Chen, A. A., Cluce, J., et al. (2025). Reproducible Brain Charts: An open data resource for mapping brain development and its associations with mental health. Neuron, 113, 3758–3779.e6. 10.1016/j.neuron.2025.08.026

Shen, X., Finn, E. S., Scheinost, D., Rosenberg, M. D., Chun, M. M., Papademetris, X., & Constable, R. T. (2017). Using connectome-based predictive modeling to predict individual behavior from brain connectivity. Nature Protocols, 12, 506–518. 10.1038/nprot.2016.178

Smith, S. M., Nichols, T. E., Vidaurre, D., Winkler, A. M., Behrens, T. E. J., Glasser, M. F., et al. (2015). A positive-negative mode of population covariation links brain connectivity, demographics and behavior. Nature Neuroscience, 18, 1565–1567. 10.1038/nn.4125

Sporns, O., & Betzel, R. F. (2016). Modular brain networks. Annual Review of Psychology, 67, 613–640. 10.1146/annurev-psych-122414-033634

Subramanian, A., Tamayo, P., Mootha, V. K., Mukherjee, S., Ebert, B. L., Gillette, M. A., et al. (2005). Gene set enrichment analysis: A knowledge-based approach for interpreting genome-wide expression profiles. Proceedings of the National Academy of Sciences of the United States of America, 102, 15545–15550. 10.1073/pnas.0506580102

Weinstein, S. M., Vandekar, S. N., Li, B., Alexander-Bloch, A. F., Raznahan, A., Li, M., et al. (2024). Network enrichment significance testing in brain–phenotype association studies. Human Brain Mapping, 45, e26714. 10.1002/hbm.26714

WheelockLab. (n.d.). Network Level Analysis (NLA) Toolbox [Computer software]. GitHub. https://github.com/WheelockLab/NetworkLevelAnalysis

Winkler, A. M., Ridgway, G. R., Webster, M. A., Smith, S. M., & Nichols, T. E. (2014). Permutation inference for the general linear model. NeuroImage, 92, 381–397. 10.1016/j.neuroimage.2014.01.060

Xia, C. H., Ma, Z., Ciric, R., Gu, S., Betzel, R. F., Kaczkurkin, A. N., et al. (2018). Linked dimensions of psychopathology and connectivity in functional brain networks. Nature Communications, 9, 3003. 10.1038/s41467-018-05317-y

Yeo, B. T. T., Krienen, F. M., Sepulcre, J., Sabuncu, M. R., Lashkari, D., Hollinshead, M., et al. (2011). The organization of the human cerebral cortex estimated by intrinsic functional connectivity. Journal of Neurophysiology, 106, 1125–1165. 10.1152/jn.00338.2011

Zalesky, A., Fornito, A., & Bullmore, E. T. (2010). Network-based statistic: Identifying differences in brain networks. NeuroImage, 53, 1197–1207. 10.1016/j.neuroimage.2010.06.041

