## Supplementary Information for "LENS: edge-set enrichment and leading-edge localization for connectome-wide association studies"

### Supplementary Methods

#### Mathematical definition of LENS

##### *Notation and edgewise association model*

Let $\mathbf{Y} = [\mathbf{y}_1, \ldots, \mathbf{y}_m] \in \mathbb{R}^{n \times m}$ denote the participant-by-edge outcome matrix for a common edge universe $\mathcal{E} = \{e_1, \ldots, e_m\}$. For edge $e$, the full model is

$$\mathbf{y}_e = \mathbf{X}\boldsymbol{\beta}_e + \boldsymbol{\varepsilon}_e,$$

where $\mathbf{X} \in \mathbb{R}^{n \times p}$ is the design matrix. For contrast $\mathbf{c} \in \mathbb{R}^p$, the studentized statistic is

$$t_e = \frac{\mathbf{c}^\mathsf{T}\widehat{\boldsymbol{\beta}}_e}{\sqrt{\mathbf{c}^\mathsf{T}\widehat{\mathrm{Var}}\left(\widehat{\boldsymbol{\beta}}_e\right)\mathbf{c}}}.$$

With residual degrees of freedom $\nu$, the corresponding partial correlation is

$$r_e = \mathrm{sign}(t_e)\sqrt{\frac{t_e^2}{t_e^2 + \nu}}.$$

For a binary group contrast coded so that $\hat{\beta}_{e,g}$ represents the adjusted group difference, the covariate-adjusted Hedges’ effect is

$$g_e = J(\nu)\frac{\hat{\beta}_{e,g}}{\hat{\sigma}_e},$$

where $\hat{\sigma}_e$ is the residual standard deviation and

$$J(\nu) \approx 1 - \frac{3}{4\nu - 1}$$

is the small-sample correction. The signed ranking statistic $s_e$ may be $t_e$, $r_e$, $g_e$, or another prespecified statistic that is comparable across edges. Its definition is held fixed across the observed and permuted datasets.

##### *Predefined edge sets*

Let $\mathcal{S}_k \subset \mathcal{E}$ be the $k$th predefined edge set, with

$$0 < |\mathcal{S}_k| < m.$$

For a node partition with network label $\ell(u) \in \{1, \ldots, M\}$, the unordered network-pair set for $a \leq b$ is

$$\mathcal{S}_{ab} = \{(u, v) \in \mathcal{E} : \{\ell(u), \ell(v)\} = \{a, b\}\}.$$

The partition generates $M(M + 1)/2$ sets. This construction is one special case; custom sets may overlap and need not form a partition of $\mathcal{E}$.

##### *Edge ranking and weighted running sum*

Let $\pi$ be a permutation of $\{1, \ldots, m\}$ such that

$$s_{\pi(1)} \geq s_{\pi(2)} \geq \cdots \geq s_{\pi(m)}.$$

Ties are resolved by the canonical edge identifier. For a target set $\mathcal{S}$ of size $m_{\mathcal{S}}$, define the hit weight at rank $i$ as

$$w_i = \left| s_{\pi(i)} \right|^p,$$

where $p \geq 0$ is the weighting exponent and $p = 1$ is the default. The total hit weight is

$$W_{\mathcal{S}} = \sum_{i : e_{\pi(i)} \in \mathcal{S}} w_i.$$

The increment at rank $i$ is

$$\Delta_i = \begin{cases} \dfrac{w_i}{W_{\mathcal{S}}}, & e_{\pi(i)} \in \mathcal{S}, \\ -\dfrac{1}{m - m_{\mathcal{S}}}, & e_{\pi(i)} \notin \mathcal{S}. \end{cases}$$

The running sum after rank $k$ is

$$RS_{\mathcal{S}}(k) = \sum_{i=1}^{k} \Delta_i, \qquad k = 1, \ldots, m.$$

By construction, $RS_{\mathcal{S}}(m) = 0$. Define

$$ES_{\mathcal{S},\text{pos}} = \max_{1 \leq k \leq m} RS_{\mathcal{S}}(k)$$

and

$$ES_{\mathcal{S},\text{neg}} = \min_{1 \leq k \leq m} RS_{\mathcal{S}}(k).$$

The signed enrichment score equals $ES_{\mathcal{S},\text{pos}}$ when $\left| ES_{\mathcal{S},\text{pos}} \right| > \left| ES_{\mathcal{S},\text{neg}} \right|$, and equals $ES_{\mathcal{S},\text{neg}}$ when $\left| ES_{\mathcal{S},\text{neg}} \right| > \left| ES_{\mathcal{S},\text{pos}} \right|$. If the absolute extrema are numerically equal, enrichment direction is marked as ambiguous. The magnitude $|s_e|^p$ determines the size of a hit increment, whereas the sign of $s_e$ determines the edge’s position in the ranking. Positive and negative enrichment therefore arise from concentration near opposite ends of one signed ranking.

##### *Freedman–Lane permutation inference*

Let $\mathbf{X}_0$ be the reduced design matrix under the null hypothesis. The reduced multivariate model is

$$\mathbf{Y} = \mathbf{X}_0\mathbf{B}_0 + \mathbf{E}_0,$$

with fitted values and residuals

$$\widehat{\mathbf{Y}}_0 = \mathbf{X}_0\widehat{\mathbf{B}}_0, \qquad \widehat{\mathbf{E}}_0 = \mathbf{Y} - \widehat{\mathbf{Y}}_0.$$

For permutation $b$, let $\mathbf{P}_b$ be a valid participant-level permutation matrix. The permuted outcome matrix is

$$\mathbf{Y}^{(b)} = \widehat{\mathbf{Y}}_0 + \mathbf{P}_b\widehat{\mathbf{E}}_0.$$

The same $\mathbf{P}_b$ is applied to every edge column. When exchangeability is restricted, $\mathbf{P}_b$ permutes participants only within the specified blocks. The full model is refitted to $\mathbf{Y}^{(b)}$, producing a new statistic for every edge. The complete edge universe is reranked, and an enrichment score $ES_{\mathcal{S}}^{(b)}$ is recalculated for each set $\mathcal{S}$. Repeating this procedure for $B$ permutations yields a set-specific null distribution.

##### *Normalized enrichment score and empirical probability*

For an observed positive score, define

$$\mu_{\mathcal{S},\mathrm{pos}} = \frac{1}{B_{\mathrm{pos}}} \sum_{b:ES_{\mathcal{S}}^{(b)}>0} ES_{\mathcal{S}}^{(b)},$$

where $B_{\mathrm{pos}}$ is the number of positive null scores. For an observed negative score, define

$$\mu_{\mathcal{S},\mathrm{neg}} = \frac{1}{B_{\mathrm{neg}}} \sum_{b:ES_{\mathcal{S}}^{(b)}<0} \left|ES_{\mathcal{S}}^{(b)}\right|.$$

For $ES_{\mathcal{S}} > 0$,

$$NES_{\mathcal{S}} = \frac{ES_{\mathcal{S}}}{\mu_{\mathcal{S},\mathrm{pos}}},$$

and for $ES_{\mathcal{S}} < 0$,

$$NES_{\mathcal{S}} = \frac{ES_{\mathcal{S}}}{\mu_{\mathcal{S},\mathrm{neg}}}.$$

The sign of $NES_{\mathcal{S}}$ retains enrichment direction. Same-direction empirical probabilities use a plus-one correction. For positive enrichment,

$$P_{\mathcal{S}} = \frac{1 + \sum_{b=1}^{B} \mathbb{I}\left(ES_{\mathcal{S}}^{(b)} \geq ES_{\mathcal{S}}\right)}{1 + \sum_{b=1}^{B} \mathbb{I}\left(ES_{\mathcal{S}}^{(b)} > 0\right)}.$$

For negative enrichment,

$$P_{\mathcal{S}} = \frac{1 + \sum_{b=1}^{B} \mathbb{I}\left(ES_{\mathcal{S}}^{(b)} \leq ES_{\mathcal{S}}\right)}{1 + \sum_{b=1}^{B} \mathbb{I}\left(ES_{\mathcal{S}}^{(b)} < 0\right)}.$$

One observed-direction $P$ value is obtained for each tested set. These values are adjusted across the declared family using the Benjamini–Hochberg procedure.

##### *Leading-edge boundary and graph reconstruction*

For positive enrichment, the boundary is the first rank at which the positive maximum is reached,

$$k_{\mathrm{pos}} = \min\{k : RS_{\mathcal{S}}(k) = ES_{\mathcal{S},\mathrm{pos}}\},$$

and the positive leading edge is

$$\mathcal{L}_{\mathrm{pos}} = \{e_{\pi(i)} \in \mathcal{S} : i \leq k_{\mathrm{pos}}\}.$$

For negative enrichment, the boundary is the last rank at which the negative minimum is reached,

$$k_{\mathrm{neg}} = \max\{k : RS_{\mathcal{S}}(k) = ES_{\mathcal{S},\mathrm{neg}}\},$$

and the negative leading edge is

$$\mathcal{L}_{\mathrm{neg}} = \{e_{\pi(i)} \in \mathcal{S} : i > k_{\mathrm{neg}}\}.$$

The selected leading edge is $\mathcal{L}_{\mathrm{pos}}$ when $ES_{\mathcal{S}} > 0$ and $\mathcal{L}_{\mathrm{neg}}$ when $ES_{\mathcal{S}} < 0$. It is reconstructed as

$$G_{\mathcal{L}} = (V_{\mathcal{L}}, \mathcal{L}),$$

where

$$V_{\mathcal{L}} = \{u : \exists v \text{ such that } (u, v) \in \mathcal{L}\}.$$

The leading edge is a deterministic subset of the observed ranked profile once the edge set, ranking statistic, weighting exponent, and tie-breaking rule have been specified. It localizes contribution to a set-level enrichment result.

#### Cross-cohort heterogeneity and concordance of age effects

At the 200-parcel resolution, edgewise heterogeneity across the five cohorts was assessed using each cohort’s adjusted age slope ($\beta$, per within-cohort SD of age) and its model-based standard error (SE). FC slopes were estimated on Fisher-z-transformed connectivity and MSN slopes on the original similarity scale. With weights $w_c = \frac{1}{\mathrm{SE}_c^2}$ and weighted mean $\bar{\beta} = \frac{\sum_c w_c \beta_c}{\sum_c w_c}$, Cochran’s $Q = \sum_c w_c \left(\beta_c - \bar{\beta}\right)^2$ was calculated, with upper-tail $P$ values obtained from a $\chi^2$ distribution with 4 degrees of freedom. Benjamini–Hochberg correction was applied across 19,900 edges separately for FC and MSN ($q \leq 0.05$). Median $I^2$ was reported across all edges, with $I^2 = 100 \max\left[0, \frac{Q - 4}{Q}\right]$ for $Q > 0$ and zero otherwise. Map concordance was assessed between the initial cohorts (HBN, PNC, NKI-RS) and the extension cohorts (BHRC, devCCNP). Within each group, edgewise age partial correlations on the original $r$ scale and network-pair normalized enrichment scores were averaged with equal cohort weights. Pearson and Spearman correlations between group means were then calculated across 19,900 edges and, separately, across the 28 network pairs (Table S18).

### Supplementary Results

#### SI1. Generative dependence structure

Figure S1 visualizes cross-edge dependence induced by the generative model across the complete sample-size and dependence grid (Table S6). The 36 M0–M1 target edges remain null in both designs. In the shared-node partial-null design, the adjacent M0–M2 set contains the injected signal. Because the displayed correlations are calculated after pooling the two simulated groups, partial-null matrices contain both random-effects dependence and covariance induced by the nonzero group effects.

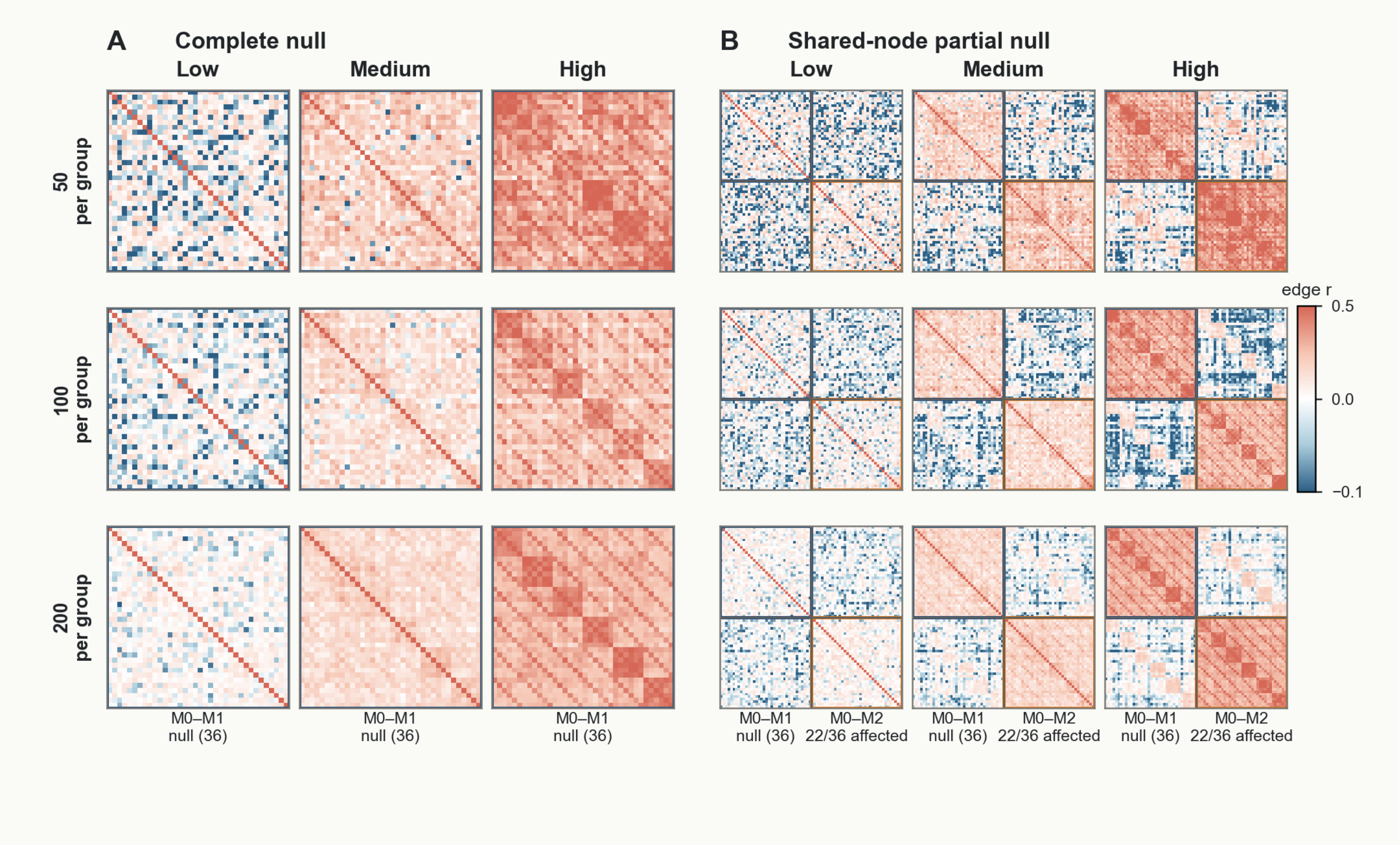


**Figure S1. Edge-dependence structure in the generative false-positive simulations. A:** Correlation matrices among the 36 M0–M1 target edges under the complete null. **B:** Correlation matrices among the 36 null M0–M1 edges and the 36 M0–M2 candidate edges under the shared-node partial null; 22 M0–M2 edges receive $\delta = 0.30$. Rows show 50, 100, and 200 participants per group; columns show low, medium, and high dependence. Matrices are calculated across both groups (total $n = 100$, 200, or 400), so partial-null correlations also reflect the injected group effect. Blue and orange outlines mark target and external candidate sets. All panels use the same color scale. Within each sample size, representative dependence conditions share a random seed. Source data are in Table S6.

### SI2. Semi-simulation false discovery and localization measures

For the injection experiments, we counted discoveries outside the injected pair as false discoveries relative to the known signal support. Let $V$ denote the number of such discoveries and $R$ the total number of corrected discoveries. We report the mean of $V/\max(R, 1)$ across the 1,000 replicates for each injection condition as the empirical false discovery rate (FDR). Under the complete null, every rejection is false, so the mean false-discovery proportion equals the probability of at least one discovery. After signal injection, empirical FDR remained approximately 0.040–0.052 across the evaluated grid (Figure S2A, Table S10).

Localization truth comprised the injected VAN–FPN edges. Precision was the fraction of selected leading edges that were injected. Recall was the fraction of injected edges recovered in the leading edge. F1 was their harmonic mean. Conditional estimates included iterations with corrected positive target detection. Unconditional estimates included all iterations and assigned zero when the target was not detected. The counts shown in Figure S2B are the numbers of target detections among the 1,000 evaluation iterations. In the weakest FC conditions, only 2, 4, or 11 detections contributed to the conditional estimates (Table S10).

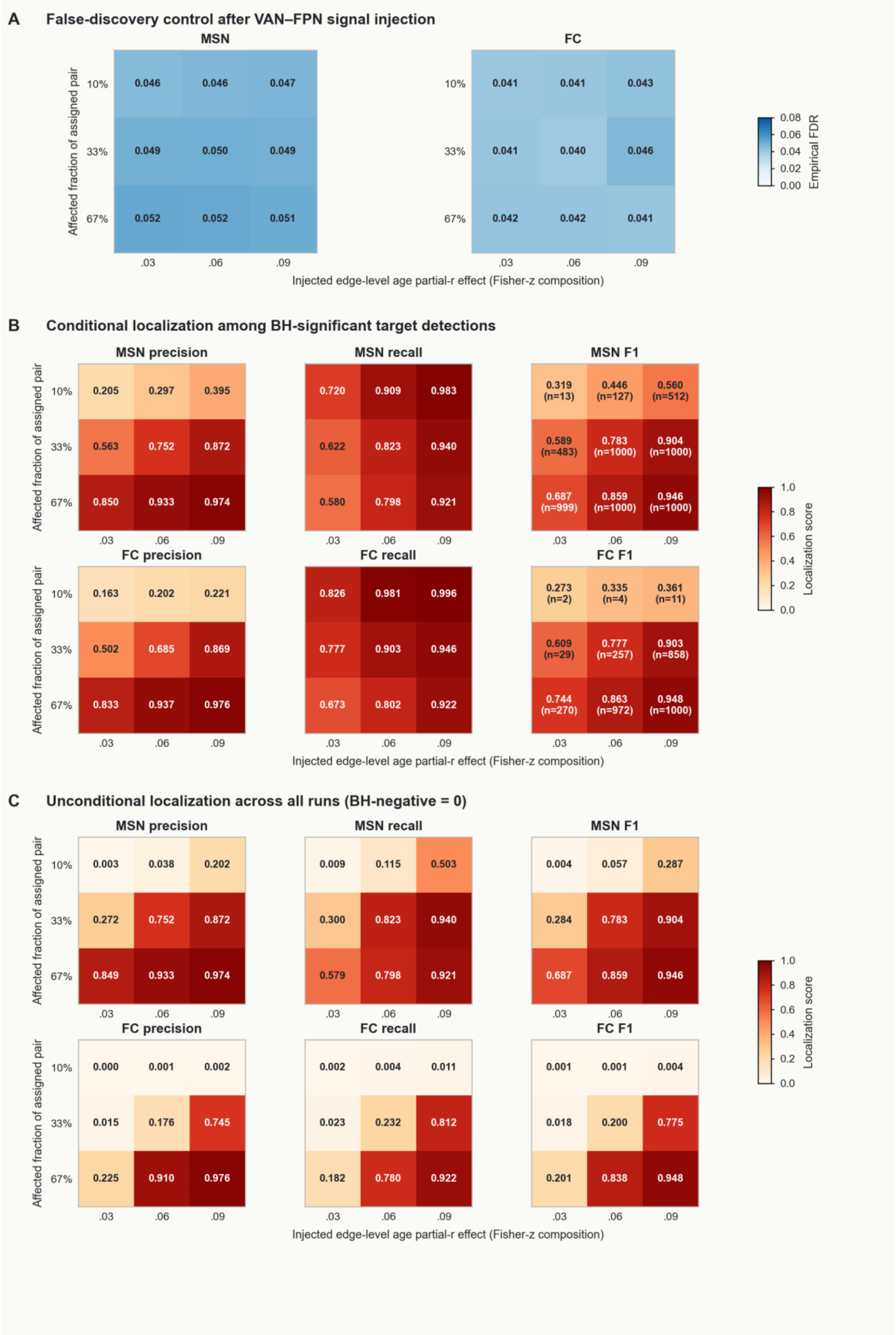


**Figure S2. False-discovery control and localization after signal injection in the PNC semi-simulation.** **A:** Empirical set-level FDR, defined as the mean false-discovery proportion across 1,000 evaluation iterations after correction across 28 pairs at $q \leq 0.05$. Only VAN–FPN receives signal. Discoveries among the other 27 pairs count as false discoveries relative to the injection. **B:** Leading-edge precision, recall, and F1 among corrected positive target detections. F1 annotations report the contributing detection counts. **C:** Unconditional localization, assigning zero to all three metrics when corrected positive target detection is absent. Rows vary the affected fraction of the 660-edge target (10%, 33%, and 67%); columns vary the Fisher-$z$-composed partial-$r$ shift (0.03, 0.06, and 0.09). The two modalities share participants, permutation indices, and affected edges. Source data are in Table S10.

### SI3. Age-related FC resolution sensitivity and supporting reproducibility statistics

The FC resolution analysis comprised all 15 cohort-resolution combinations (Table S15), with 5,000 permutations in each. Common-run samples were HBN $n = 1{,}421$, PNC $n = 1{,}224$, NKI-RS $n = 405$, BHRC $n = 545$, and devCCNP $n = 189$. The BHRC and devCCNP 200-node sensitivity matrices were reaggregated from the same valid runs used at 100 and 300 nodes.

At 100, 200, and 300 nodes, respectively, the numbers of significant network pairs were 4, 4, and 4 in HBN, 2, 5, and 5 in PNC, 0, 3, and 2 in NKI-RS, 0, 1, and 0 in BHRC, and 0 at all three resolutions in devCCNP (Figure S3A, Table S15). In HBN, the 200-node VIS–SMN result was below the nominal P threshold but did not survive correction (NES = 1.953, $P = 0.00967$, $q = 0.0541$). In BHRC, within-DMN enrichment was significant in the 545-participant common-run sample (NES = 2.102, $q = 0.0442$). No pair survived correction in the 546-participant primary sample (Table S14). Within-cohort NES correlations across resolutions ranged from 0.891 to 0.994 (Table S17). For 100 versus 200, 100 versus 300, and 200 versus 300 nodes, respectively, correlations were 0.891, 0.899, and 0.984 in BHRC and 0.926, 0.933, and 0.955 in devCCNP. Figure S3B shows trajectories for DAN–VAN, VAN–VAN, and VAN–DMN.

All six eligible cohort-pair leading-edge overlap tests for DAN–VAN and VAN–VAN remained significant after correction. DAN–VAN Dice coefficients ranged from 0.762 to 0.817, compared with size-matched expectations of 0.680–0.718. VAN–VAN Dice coefficients ranged from 0.835 to 0.900, compared with expectations of 0.772–0.799. The observed and expected overlaps, exact upper-tail P values, and six-test BH q values are provided in Table S19.

For FC, 2,887 of 19,900 edges (14.5%) showed significant between-cohort heterogeneity after BH correction, and median $I^2$ was 38.8%. The mean edge-effect maps of the HBN/PNC/NKI-RS and BHRC/devCCNP groups correlated at $r = 0.248$. The corresponding network-pair NES correlation was $\rho = 0.171$ (Table S18).

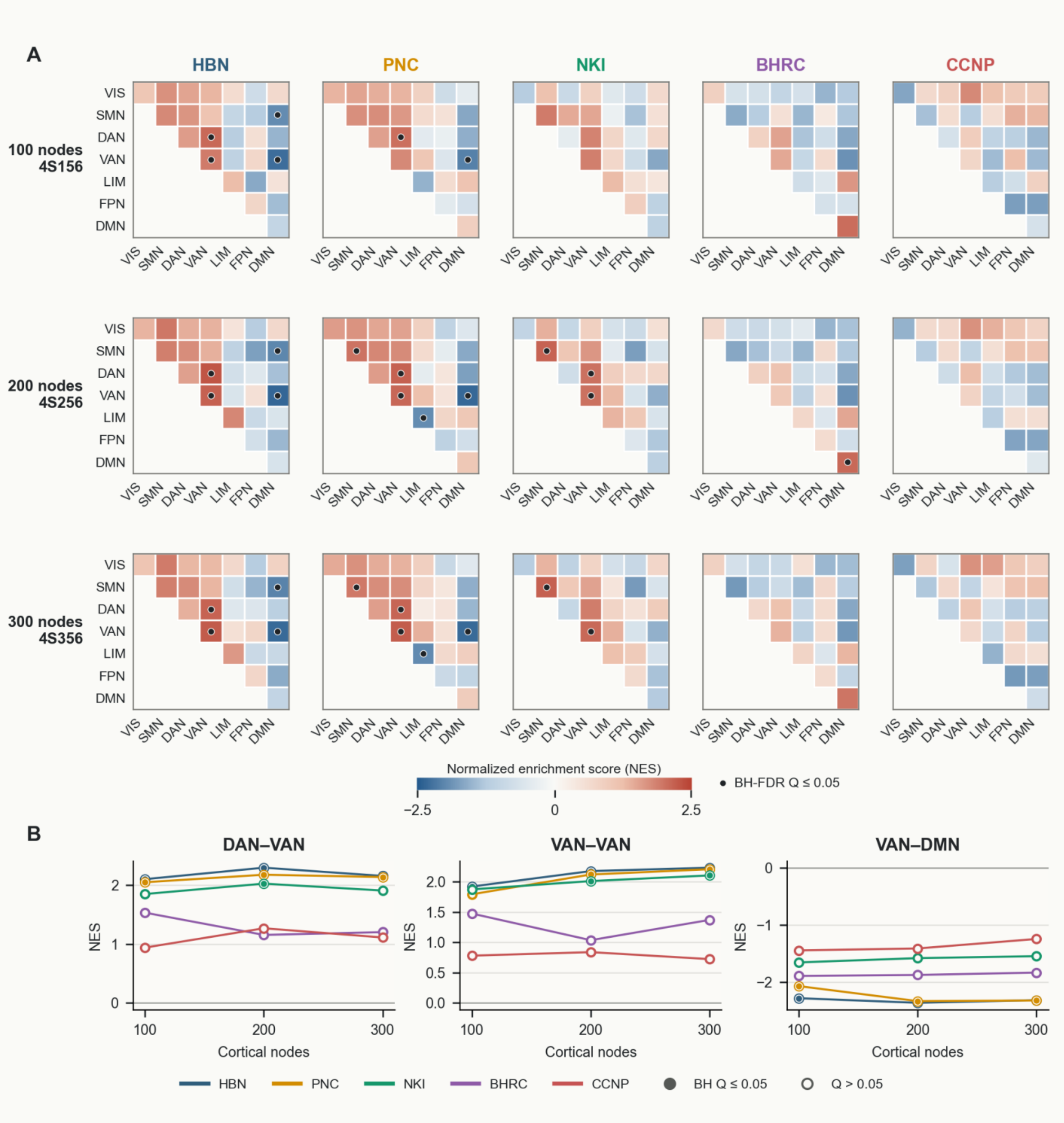


**Figure S3. Atlas-resolution sensitivity of age-related FC enrichment.** **A:** Network-pair NES at 100, 200, and 300 cortical nodes (4S156, 4S256, and 4S356) in all five cohorts. Black points denote $q \leq 0.05$ after correction across 28 pairs within each cohort-resolution analysis. **B:** NES trajectories for DAN–VAN, VAN–VAN, and VAN–DMN; filled points denote $q \leq 0.05$ and hollow points denote $q > 0.05$. Each cohort uses the same participants and valid runs across resolutions: HBN $n = 1{,}421$, PNC $n = 1{,}224$, NKI-RS $n = 405$, BHRC $n = 545$, and devCCNP $n = 189$. The common-run BHRC and devCCNP samples differ slightly from the primary samples in Figure 4. Every analysis uses 5,000 within-site permutations. Source data are in Table S15.

### SI4. Corresponding age-related MSN analysis

At the primary 200-node resolution, LENS identified five age-associated MSN sets in HBN, nine in PNC, and two in NKI-RS. No set survived correction in BHRC or devCCNP (Figure S4A,C,E, Table S14). Three effects were supported in the same direction across two cohorts. Positive SMN–VAN enrichment was present in HBN (NES = 1.858, $q = 0.00920$) and PNC (NES = 1.597, $q = 0.03418$). Positive within-VIS enrichment was present in HBN (NES = 2.181, $q = 0.00920$) and NKI-RS (NES = 2.090, $q = 0.01164$). Negative LIM–FPN enrichment was present in PNC (NES = −1.598, $q = 0.00896$) and NKI-RS (NES = −1.558, $q = 0.01164$). No MSN set showed corrected same-direction enrichment in three or more cohorts.

The leading edges of all three pairwise replicated MSN sets overlapped more than expected from their observed sizes. For SMN–VAN, HBN and PNC shared 163 edges compared with 77.6 expected, yielding an enrichment ratio of 2.10 and an observed Dice coefficient of 0.664 compared with an expected value of 0.316. For within-VIS, HBN and NKI-RS shared 126 edges compared with 81.2 expected; observed and expected Dice coefficients were 0.692 and 0.446. For LIM–FPN, PNC and NKI-RS shared 75 edges compared with 32.4 expected; observed and expected Dice coefficients were 0.694 and 0.300. All three overlap tests remained significant after correction, with $q < 5.0 \times 10^{-20}$. Table S19 gives the exact P values and q values for this three-test family under the uniform within-pair reference.

MSN edge-level heterogeneity exceeded that observed for FC. A total of 6,753 of 19,900 edges (33.9%) showed significant Cochran $Q$ heterogeneity after correction, and median $I^2$ was 53.2%. The mean HBN/PNC/NKI-RS edge map correlated with the mean BHRC/devCCNP map at Pearson $r = 0.274$, whereas the corresponding network-pair NES correlation was Spearman $\rho = 0.261$ (Table S18).

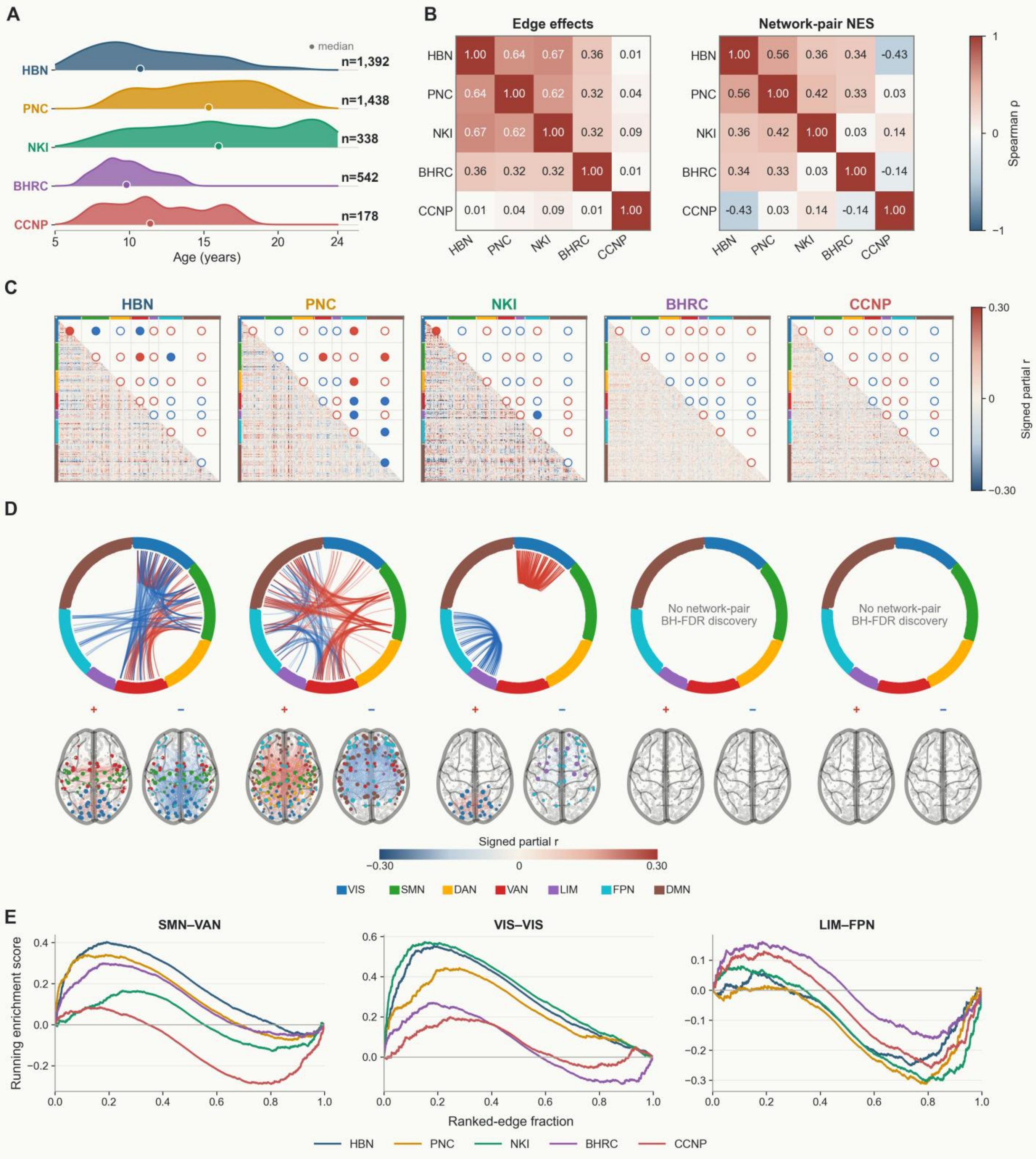


**Figure S4. Age-related morphological-similarity enrichment across five cohorts.** **A:** Age distributions and sample sizes for the 200-node MSN analysis. **B:** Cross-cohort Spearman correlations of edgewise age effects and network-pair NES. **C:** Edgewise partial-$r$ matrices with overlaid network-pair enrichment direction and corrected significance (filled circles, $q \leq 0.05$). **D:** Leading-edge localization in circular and anatomical views, separated by enrichment direction. Edge colors indicate age partial $r$, and node colors indicate Yeo network. Circular plots show up to 120 leading edges per direction, ranked by absolute edge effect. Anatomical plots show all leading edges of the significant sets. **E:** Running-sum profiles for the pairwise-supported SMN–VAN, VIS–VIS, and LIM–FPN sets. Models adjust for sex, eTIV, Euler number, and site; inference uses 5,000 within-site permutations and correction across 28 network pairs. Source data are in Tables S13, S14, S16 and S20–S22.

### SI5. Age-related MSN atlas-resolution sensitivity

MSN analyses used identical participant samples at all three resolutions within each cohort. Cross-resolution NES correlations ranged from 0.524 to 0.965, and directional agreement ranged from 71.4% to 96.4% (Table S17). Discovery counts at 100, 200, and 300 nodes were 7, 5, and 5 for HBN; 7, 9, and 7 for PNC; 1, 2, and 5 for NKI-RS; and 0 at every resolution for BHRC and devCCNP (Figure S5A, Table S15). Selected-pair trajectories showed that effect direction and corrected significance were not uniformly stable across cohorts and resolutions (Figure S5B). NKI-RS SMN–VAN and devCCNP VIS–VIS, for example, changed NES sign at 300 nodes.

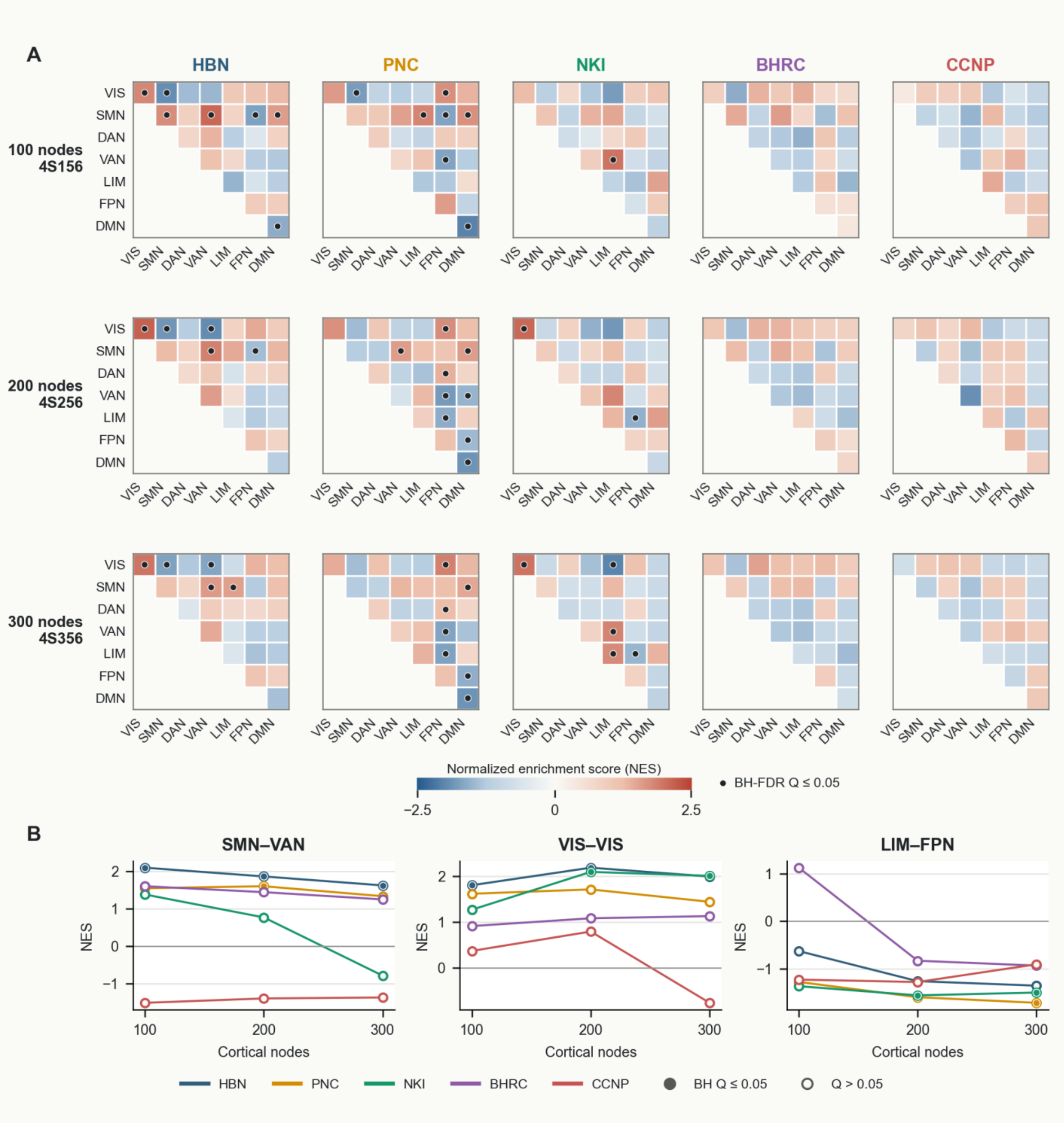



**Figure S5. Atlas-resolution sensitivity of age-related MSN enrichment.** **A:** MSN network-pair NES at 100, 200, and 300 cortical nodes in five cohorts. Black points denote $q \leq 0.05$ after correction across 28 pairs. **B:** NES trajectories for SMN–VAN, VIS–VIS, and LIM–FPN; filled points denote $q \leq 0.05$ and hollow points denote $q > 0.05$. Participant samples are fixed within cohort across resolutions: HBN $n = 1{,}392$, PNC $n = 1{,}438$, NKI-RS $n = 338$, BHRC $n = 542$, and devCCNP $n = 178$. Every analysis uses 5,000 within-site permutations. Source data are in Table S15.

### SI6. PET-defined edge sets in age-related FC and MSN

In the age–FC analysis at 200 parcels, NET-rich edges showed positive enrichment in PNC (NES = 2.036, $P = 0.00238$, $q = 0.0452$) and NKI-RS (NES = 2.069, $P = 0.00163$, $q = 0.0310$) after correction across all 19 targets (Figure S6, Table S26). HBN showed positive nominal enrichment (NES = 1.728, $P = 0.0250$, $q = 0.0951$). No other target survived correction in the FC analyses. mGluR5-rich edges showed nominal negative enrichment in HBN and PNC ($q = 0.0951$ and 0.1932, respectively). The 5-HT2A-rich set had negative NES values in all five cohorts.

Selecting the top 10% of parcels instead of the top 20% reduced the set size from 780 to 190 edges. NET enrichment remained positive in PNC and NKI-RS but did not survive correction ($q = 0.278$ and 0.0510, respectively). Table S26 contains all 190 primary results and the 200-parcel threshold comparison for the nine cohort–modality combinations with matched inputs. The BHRC FC comparison was excluded because session selection differed.

In the age–MSN analysis (Figure 5), D1-rich edges also showed nominal negative enrichment in BHRC ($P = 0.0185$, $q = 0.299$). In PNC, negative enrichment survived correction for four additional targets, 5-HT2A ($q = 0.00253$), 5-HT6 ($q = 0.0229$), CB1 ($q = 0.0114$) and MOR ($q = 0.00253$). Nominal findings included negative mGluR5 enrichment in PNC ($q = 0.113$) and positive $GABA_A$ enrichment in BHRC ($q = 0.299$).

**Table S33. Age–MSN enrichment among D1-rich edges across atlas resolutions and parcel-selection thresholds.**

| Cohort | Top 20% of parcels | | | Top 10% of parcels | | |
|---|---|---|---|---|---|---|
| | **100** | **200** | **300** | **100** | **200** | **300** |
| HBN | **0.0153** | **0.0077** | **0.0076** | **0.0340** | **0.0308** | **0.0077** |
| PNC | **0.0075** | **0.0025** | **0.0019** | **0.0152** | **0.0341** | 0.0698 |
| NKI-RS | 0.6446 | **0.0380** | 0.1533 | 0.4042 | 0.3099 | 0.0811 |
| BHRC | 0.4374 | 0.2994 | 0.2149 | 0.8550 | 0.6472 | 0.6118 |
| devCCNP | 0.3952 | 0.5461 | 0.3729 | 0.8737 | 0.9124 | 0.9317 |

Columns give the number of cortical parcels. Values are BH-adjusted q values across 19 PET targets within each cohort, resolution and threshold. Bold values indicate $q \leq 0.05$. All significant D1 results were negative. The primary analysis used 200 parcels and the top 20% threshold. The six settings reuse the same participants within each cohort.

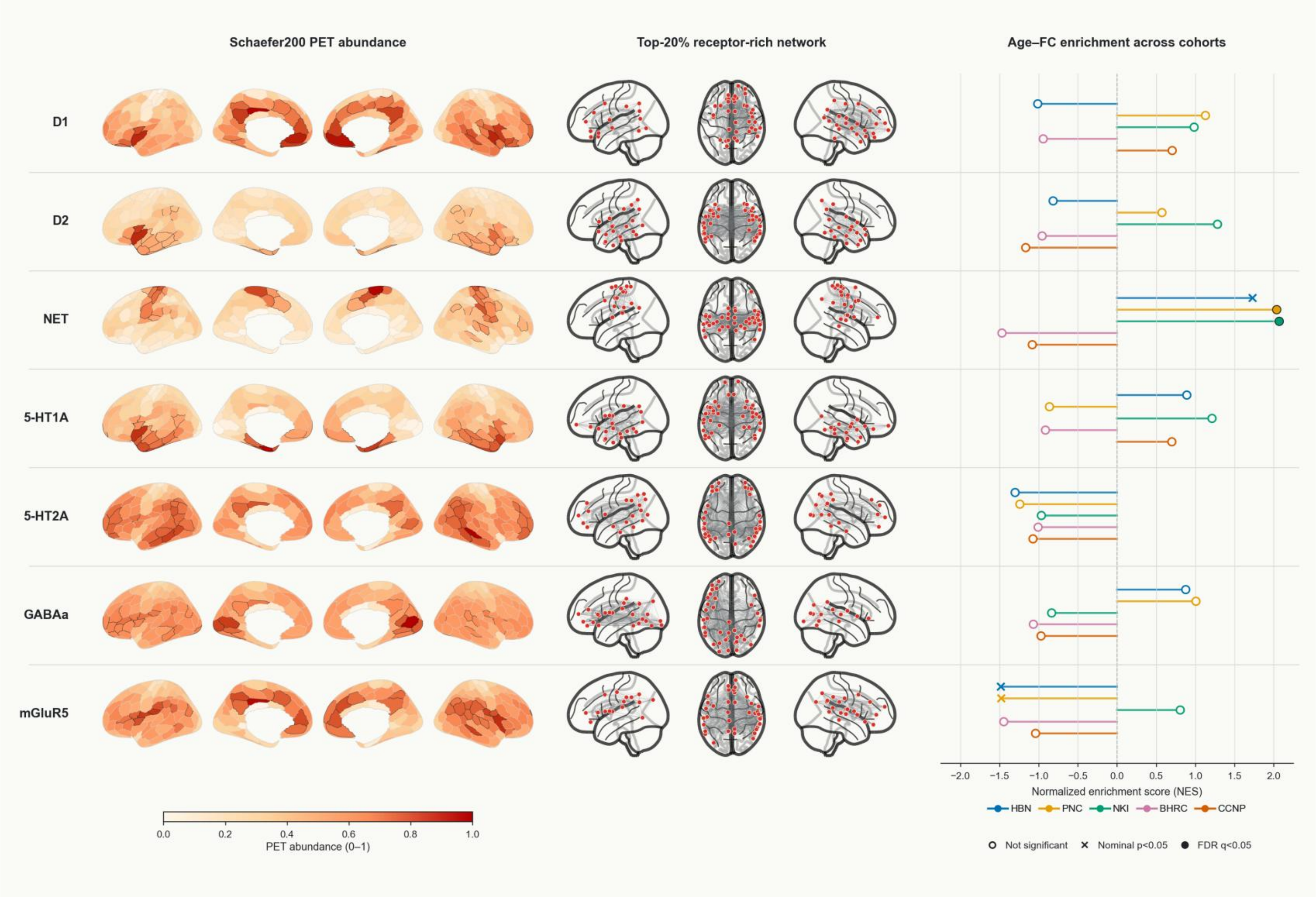


**Figure S6. Age-related FC enrichment in predefined PET receptor- and transporter-rich edge sets.** The panel shows the same seven targets as Figure 5. Each set contains the 780 edges joining its 40 selected parcels. **Left:** Processed PET abundance and top-20% parcel outlines. **Middle:** Predefined molecular edge sets. **Right:** Cohort-specific age–FC NES. Hollow circles denote $P \geq 0.05$, crosses denote nominal $P < 0.05$ without corrected significance, and filled circles denote $q < 0.05$. BH correction covers all 19 targets within each cohort, separately from MSN. FC models adjust for sex, site, weighted mean framewise displacement and log-transformed retained scan duration and use 5,000 within-site Freedman–Lane permutations. Source data are in Tables S23–S26.
